# Malaria vaccine candidates Pfs230 and Pfs48/45 have distinct sex-specific functions

**DOI:** 10.64898/2026.12.18.775132

**Authors:** Ezra T. Bekkering, Mariangela Longobardi, Rianne Stoter, Geert-Jan van Gemert, Randy Yoo, Silvia Tassan-Lugrezin, Laura J. Akkerman, Jean-Philippe Julien, Teun Bousema, Taco W.A. Kooij, Matthijs M. Jore

## Abstract

Malaria transmission via mosquitoes relies on the uptake of male and female parasites that activate in the mosquito midgut, undergo fertilisation and ultimately develop into oocysts. The gamete surface proteins Pfs230 and Pfs48/45 form a complex that is important for oocyst formation. Despite their clinical relevance as leading transmission-blocking vaccine candidates, the molecular functions of these gamete surface proteins remain unclear. Here, we generate and systematically characterize *Plasmodium falciparum* stable *pfs230* and *pfs48/45* gene knockout and truncation lines. We show that Pfs48/45 expression is essential to retain Pfs230 on the parasite plasma membrane. Deletion of *pfs230* and *pfs48/45* led to an almost complete loss and a reduction of exflagellation centre formation (*i.e.* male gamete – red blood cell interactions), respectively. In contrast, Pfs230 membrane dissociation leads to the formation of larger exflagellation centres. Female and male parasites that lack Pfs230 or Pfs48/45 could still interact with each other. Parasites lacking Pfs230 show approximately 90% reduction in oocyst intensity in mosquito feeding assays with *Anopheles stephensi* mosquitoes. Mosquito infection can be restored by crossing the Pfs230 knockout line with healthy male but not female parasites, showing the importance of Pfs230 for male fertility. Parasites lacking Pfs48/45 almost completely fail to infect mosquitoes (>99% reduction in oocyst intensity). In contrast to Pfs230 knockout parasites, the lack of infectivity can be restored by addition of healthy female parasites, demonstrating that Pfs48/45 is essential for female fertility. These data show that Pfs48/45 and Pfs230, despite forming a complex on the surface of both parasite sexes, have distinct sex-specific functions in the human malaria parasite *P. falciparum*. Our work provides new insights into the fertilisation process of human malaria parasites and sheds new light on the biological function of two malaria vaccine candidate antigens.

## Introduction

Malaria parasites are efficiently transmitted from one person to the next via *Anopheles* mosquitoes (1, 2). In recent years, two malaria vaccines targeting the pre-erythrocytic stages of *Plasmodium falciparum*, the causative pathogen of most malaria-related deaths, were approved for implementation (3, 4). Partial protection against clinical malaria and asymptomatic parasite carriage and relatively quick waning of antibody titres in vaccinated individuals highlight the need for additional immunization approaches (5–7). Transmission-blocking vaccines (TBVs) aim to lower the burden of malaria in a population by preventing human-to-mosquito malaria transmission (8, 9). During this developmental bottleneck, mature gametocytes found in the bloodstream of malaria-infected individuals are taken up in the bloodmeal of *Anopheles* mosquitoes. Inside the mosquito midgut, gametocytes, sensing the change of environment, undergo gametogenesis and egress from their red blood cells (RBCs) (10). Male parasites undergo three rapid rounds of endomitosis, creating eight motile flagellar microgametes (11). Upon egress, microgametes (either still attached to or detached from their residual body) bind to RBCs to form “exflagellation centres”, a poorly understood phenomenon that is thought to be necessary for efficient malaria parasite fertilisation and transmission (12). The male microgamete migrates through the bloodmeal to locate and fuse with a female macrogamete, resulting in a zygote. The zygote matures into a motile cell called the ookinete that traverses the midgut epithelium and forms an oocyst. Inside the oocyst thousands of sporozoites are formed that egress from the oocyst once matured and migrate to the mosquito salivary gland whereupon they are ready to infect the next person.

TBVs aim to induce transmission-blocking antibodies that target parasite proteins expressed during the mosquito midgut stage, inhibiting gamete fertilisation and oocyst formation. Gametocyte antigens Pfs230 and Pfs48/45 were among the first identified proteins that were targets for antibodies with potent malaria transmission-reducing activity (TRA) (13–15). Although additional TBV candidate antigens have since then been reported (reviewed in *e.g.* (16)), Pfs230 and Pfs48/45 remain the leading targets for vaccine development (17–23). While the first clinical trial with a Pfs48/45-based vaccine achieved only low levels of TRA (20), TBV candidate Pfs230D1-EPA/AS01 showed promising results (21). In a clinical trial in Mali, volunteers that were vaccinated with Pfs230D1-EPA/AS01 following a 0-, 1-, 4-, 16-month schedule showed an overall 77% reduction in proportion infected mosquitoes during a 2-year period (21). Furthermore, vaccines that combine potent epitopes of both antigens have shown high TRA in pre-clinical trials (24) and phase I-II clinical trials (22, 23, 25).

Despite the clinical importance of Pfs230 (Pf3D7_0209000) and Pfs48/45 (Pf3D7_1346700), our understanding of their molecular functions is incomplete. Both Pfs230 and Pfs48/45 belong to the class of 6-cysteine (6-Cys) domain proteins, containing fourteen and three 6-Cys domains, respectively (26). The two proteins are expressed in gametocytes and gametes of both sexes. Pfs230 is expressed as a 360 kDa protein, which is processed into two isoforms (300 and 307 kDa) upon gametogenesis by proteolytical removal of its 50 kDa Pro-domain (27). Pfs48/45 is predicted to have a GPI-anchor and has been shown to form a stable complex with Pfs230 on the gametocyte’s parasite plasma membrane (PPM) (28–30). *pfs48/45* knockout (KO) parasites were initially reported to not retain Pfs230 on their PPM (31). However, a more recent report suggested that a small proportion of gametes remain Pfs230-positive in the absence of Pfs48/45 (32).

In the early 2000s, the first genetic mutant parasites were created to characterize the molecular function of the Pfs230:Pfs48/45 complex. In *P. falciparum*, Van Dijk and colleagues characterized the 48/45KoF1-3 clones, in which the *pfs48/45* gene was disrupted (33). Eksi *et al.* created a *pfs230 P. falciparum* KO line, 230Δ1 that only expressed part of the Pro-domain and lacked all fourteen 6-Cys domains (34). Deletion of either *pfs230* or *pfs48/45* did not perturb asexual blood stage or gametocyte development. Yet, KO of *pfs48/45* led to an almost complete loss of oocyst formation in *Anopheles stephensi* mosquitoes (33), while *pfs230* KO led to a stark reduction (>90%) in oocyst intensity (31). 230Δ1 parasites were found to be unable to interact with RBCs to form exflagellation centres (31). The role of Pfs48/45 in exflagellation centre formation remains unclear; an initial study reported 48/45KoF1 had no defect in exflagellation centre formation (33), while a follow-up study reported that the vast majority (82%) of 48/45KoF1 microgametes were unable to form exflagellation centres with the remaining microgametes forming smaller exflagellation centres than wildtype parasites (31).

To further unravel the molecular roles of Pfs230 and Pfs48/45, Van Dijk and colleagues used the murine malaria model *Plasmodium berghei*. In mosquito infection experiments, both *pbs230* and *pbs48/45* KOs showed similar reductions in oocyst density as observed for *P. falciparum* orthologues (33, 35). In crossing experiments with sex-specific lines, they demonstrated that only the male microgametes are affected by *pbs230* and *pbs48/45* gene deletions, while female macrogametes remain fertile (33, 35). Unlike *P. falciparum*, *P. berghei* parasites undergo gamete fertilisation *in vitro* efficiently, allowing further *in vitro* characterization. In *in vitro* fertilisation experiments, gene deletion of *pbs48/45* completely prevented the attachment of male microgametes to female parasites and thus fertilisation (33, 36), while *pbs230* KO starkly reduced male-female attachments (35). Pbs48/45 is therefore considered to play an essential role in the adhesion of male gametes to their female counterparts. However, unlike what was observed for the *P. falciparum* 230Δ1 KO line, *pbs230* KO parasites were able to form exflagellation centres (35), highlighting that there could be crucial differences in the molecular function of these two orthologues. Nonetheless, based on the crossing experiments with *P. berghei* orthologues, it is currently assumed that both Pfs230 and Pfs48/45 are important for male fertility.

Our current understanding of the molecular function of the Pfs230:Pfs48/45 complex is thus filled with contradicting information and heavily relies on the knowledge of *P. berghei* orthologues. Recently, we and others presented the structure of the endogenous Pfs230:Pfs48/45 complex, which revealed that the C-terminal 6-Cys domains Pfs230D13/14 of Pfs230 are essential for Pfs230 membrane-retention in gametocytes and gametes (29, 30). Although Dietrich *et al.* reported that a clonal Pfs230-truncated parasite lacking Pfs230D13/14 phenocopied *pfs230* KO in mosquito infection assays (30), we presented two independent isogenic *P. falciparum* lines that express truncated versions of Pfs230 (230^trunc^ parasite lines) which were able to efficiently infect *An. stephensi* mosquitoes (29). To address some of these contradictory findings, we set out to systematically characterize the function of Pfs230 and Pfs48/45 during *P. falciparum* transmission to mosquitoes using a set of new stable genetic mutants. We confirm that ablation of Pfs230 expression prevents microgametes from attaching to RBCs. In contrast, membrane dissociation of Pfs230 leads to an increase in microgamete-RBC interactions. We provide evidence that loss of *pfs48/45* leads to a complete loss of Pfs230 on the PPM and that *pfs48/45* KO results in a decrease but not ablation of microgamete-RBC interactions. Finally, we show that, while *pfs230* KO leads to infertility specifically in male microgametes in *P. falciparum*, *pfs48/45* KO instead leads to a near complete loss of fertility in female malaria parasites. This shows that Pfs48/45 and Pfs230, despite forming a complex with each other, have two distinct sex-specific functions.

## Results

### Generation of stable Pfs230 and Pfs48/45 knockout lines

To better understand the molecular function of the Pfs230:Pfs48/45 complex, we set out to systematically characterize the transmission phenotypes of published and newly generated *pfs48/45* and *pfs230* KO and *pfs230* truncation *P. falciparum* parasite lines. The original 230Δ1 and 4845KoF1 lines were obtained by gene disruption through single-crossover homologous recombination, with the inherent risk of reversions to wildtype genotypes (37). Indeed, in our initial experiments, we consistently observed a small population (<5%) of wildtype Pfs230-positive or Pfs48/45-positive gametes in suspension immunofluorescence assays for both original parasite lines (**Fig S1**), even when constant drug pressure was applied to the asexual blood-stage culture.

Since the presence of a small population of wildtype parasites could influence fertilisation and infection outcomes, we designed and generated stable KO parasite lines. We created a *pfs230* KO (230^KO^) and *pfs48/45* KO (48/45^KO^) using a CRISPR-Cas9-based double-crossover targeted replacement strategy (**Fig S2A-B**). Correct integration of the *mCherry* selection cassette and the absence of the wildtype gene were verified by diagnostic PCR. To exclude off-target effects in these KO mutant lines, we attempted to create complemented parasite lines by re-inserting the wildtype gene in the KO lines. We successfully created a 48/45^comp^ line (**Fig S2C**) but the large size of *pfs230* (>12 kb open reading frame) precluded the generation of the homology-directed repair (HDR) template required to create a 230^comp^ line.

### Pfs48/45 is essential for Pfs230 membrane retention

Having obtained stable wildtype-free KO parasite lines, we first characterized the effect of *pfs48/45* KO on Pfs230 membrane retention, and vice versa. Western blotting confirmed that although Pfs230 is still expressed in intact mature 48/45^KO^ gametocytes (**Fig S2D**), permeabilization of the two outer membranes (RBC and PVM) by saponin lysis ablated Pfs230 signal from the parasite (**Fig S2E**). Pfs48/45 was still membrane-associated in saponin-lysed Pfs230^KO^ parasites (**Fig S2F**). Immunofluorescence microscopy confirmed that Pfs230 was still localized around the parasite membrane in intact 48/45^KO^ gametocytes (**Fig S3A**). To test Pfs230 membrane retention, we performed suspension immunofluorescence assays experiments on saponin-lysed gametocytes (**Fig 1A**) and female gametes (**Fig 1B**). Since Pfs48/45 antibodies can affect the binding of Pfs230 antibodies (29, 30), we stained the parasites with the single antibodies separately. As expected, NF54 wildtype and 48/45^comp^ parasites stained positive for both Pfs230 and Pfs48/45. However, 230^KO^ parasites were only positive for Pfs48/45 and 48/45^KO^ parasites were negative for both Pfs230 and Pfs48/45. This demonstrates that Pfs48/45 is needed to retain Pfs230 on the PPM. When total antibody signal was quantified, the α-Pfs48/45 antibody 45.1 seemed to bind slightly stronger to 230^KO^ gametes (**Fig 1C**), likely because the 45.1 epitope is partially occluded by Pfs230 binding in the Pfs230:Pfs48/45 complex (29, 30).

**Fig 1:**
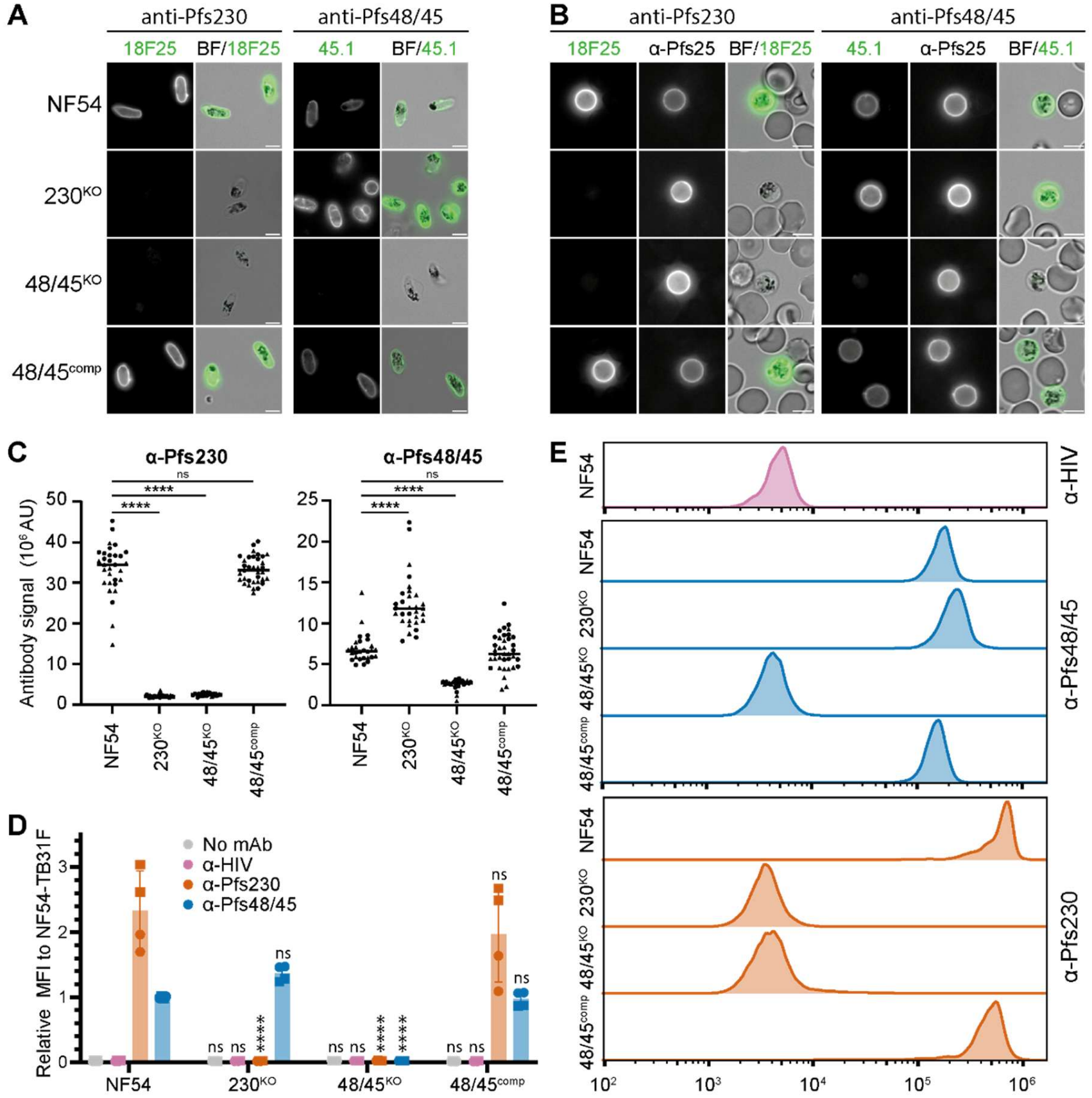
**Absence of Pfs48/45 leads to loss of Pfs230 retention on parasite plasma membrane**. **(A-B)** Representative suspension immunofluorescence microscopy (SIFA) images of Pfs230 (left) and Pfs48/45 (right) surface localization in NF54 wildtype, Pfs230^KO^, Pfs48/45^KO^, and Pfs48/45^comp^ saponin-treated stage V gametocytes (A) or female gametes (B). Scale bars 5 µm. **(C)** Quantification of antibody signal from SIFA experiments on female gametes in (B). Statistical test: Kruskal-Wallis test with post-hoc Dunn’s multiple comparison comparing to NF54 wildtype signal. **(D)** Antibody binding to female gametes in gamete binding assays, using PGDM1400 (α-HIV envelope protein, negative control), RUPA-55 (α-Pfs230), and TB31F (α-Pfs48/45). Mean Fluorescence Intensities (MFI) were normalized to NF54-TB31F MFI to allow comparisons between experiments. Data points represent means from two independent experiments with two technical replicates each. Error bars represent standard deviations. Statistical test: Ordinary two-way ANOVA with post-hoc Dunnett’s multiple comparisons test with single-pooled variance to test differences compared with NF54. **(E)** Representative histogram of gamete binding assay results in (D). Fluorescence of NF54 with α-HIV mAb PGDM1400 are shown as a representative sample of background fluorescence. All figures: ns = non-significant; ****: *p* < 0.0001.

Finally, we used flow cytometry to quantify Pfs230 membrane retention for a large population of parasites (**Fig 1D**). First, we saw a similar trend where binding of a potent α-Pfs48/45 antibody (TB31F) was slightly increased for 230^KO^ parasites compared to NF54 wildtype parasites, albeit non-significantly (p=0.053). On an average population level, 48/45^KO^ parasites showed no increase in mean fluorescence intensity for α-Pfs230 (p>0.9999) nor α-Pfs48/45 (p>0.9999) antibodies compared to the negative control antibody PGDM1400, confirming that 48/45^KO^ macrogametes lack surface-localized Pfs230 and Pfs48/45. We observed no sub-population of 48/45^KO^ parasites that are Pfs230-positive (**Fig 1E**). Combined, this shows that ablation of Pfs48/45 expression leads to a complete loss of retention of Pfs230 on the PPM.

### Pfs230 expression but not membrane retention is important for microgamete-RBC interaction

When we characterized the 48/45Ko1 parasite line, we observed extensive exflagellation centre formation in some biological replicates, which contradicts the previously reported loss of exflagellation centre formation for this line (31). This discrepancy may be due to the presence of wildtype-reverted parasites. Therefore, we determined whether our newly generated stable KO lines 230^KO^ and 48/45^KO^ gametocytes could form exflagellation centres *in vitro* (38). Both KO parasite lines were still able to undergo gametogenesis and generate moving flagellar microgametes, but they showed different levels of attachment to RBCs (**Fig 2A, Fig S4A)**. Therefore, we quantified the number of RBCs per exflagellation centre for NF54, 230^KO^, 48/45^KO^, and 48/45^comp^ parasites (**Fig 2B, Fig S4B, Supplementary Information 1**). After emerging from their erythrocyte, wildtype microgametes interacted extensively with neighbouring RBCs, often followed by the RBC moving towards the residual body and remaining attached there. The number of RBCs per exflagellation centre varied extensively (range: 0 – 21), with a median (x̃) of 5 RBCs per exflagellating male gamete. On the other hand, most 230^KO^ microgametes (x̃ = 0) were found to not attach to neighbouring RBCs (65%) or to only 1 RBC (20%). This percentage is likely an underestimation, since microgametes with no attached RBC are small and move rapidly through the solution in all *z-*planes and may thus be more easily missed by microscopy. Interestingly, a small percentage of 230^KO^ microgametes still formed larger exflagellation centres, which we confirmed to be 230^KO^ parasites using the integrated mCherry marker (**Fig S4C**). Overall, the 48/45^KO^ parasites formed smaller exflagellation centres (x̃ = 2). A larger proportion of 48/45^KO^ microgametes (22%) compared to wildtype (2.0%) or 48/45^comp^ (1.7%) parasites was not attached to an RBC, but this proportion is much smaller than for 230^KO^ parasites (**Fig S4B**). This exflagellation phenotype was reverted to wildtype-level in the 48/45^comp^ parasites (x̃ = 5). In conclusion, both Pfs230 and Pfs48/45 play a role during exflagellation centre formation, although to a different extent.

**Figure 2:**
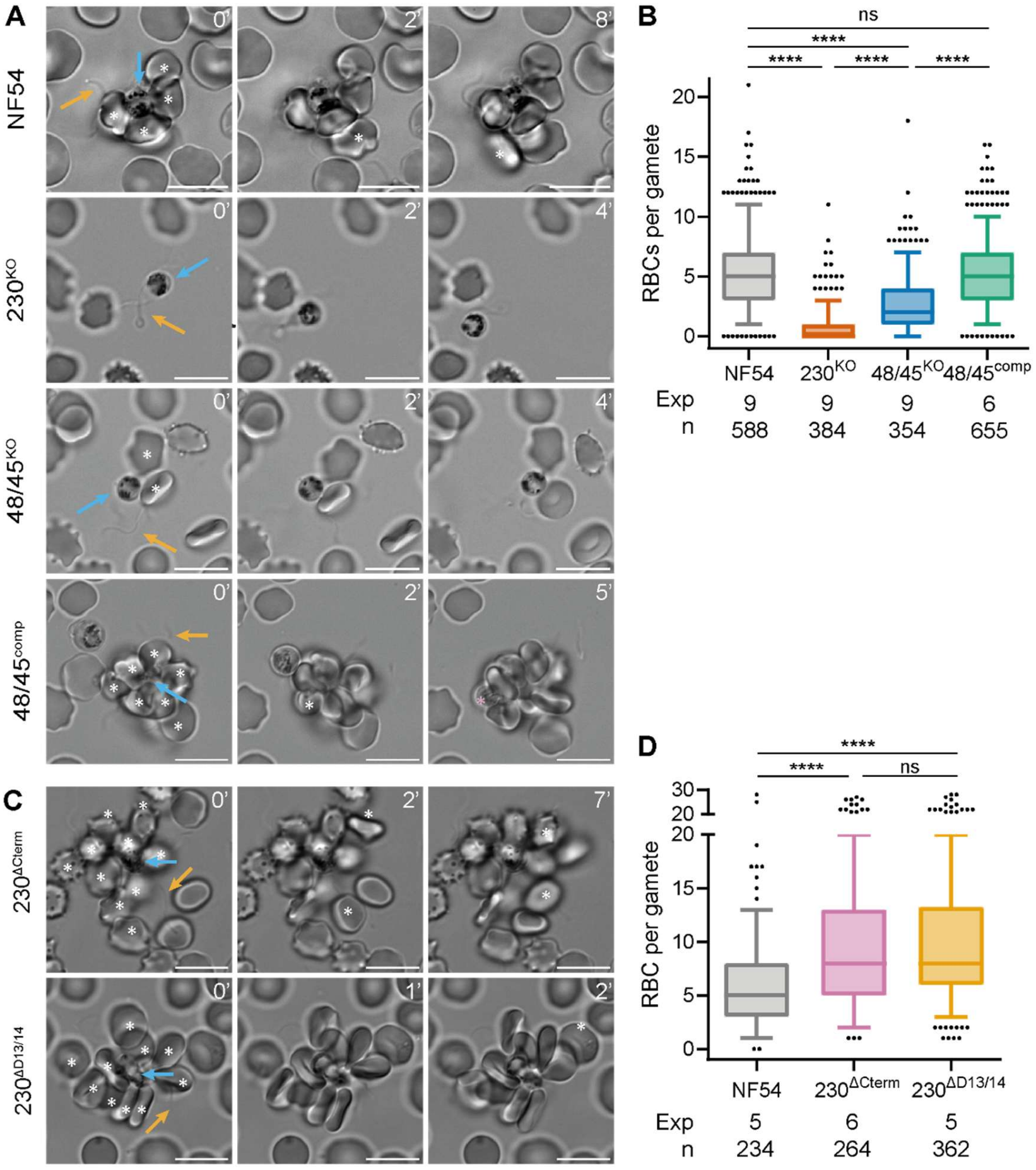
P**f**s230 **and Pfs48/45 are important for microgamete-RBC interaction. (A)** Representative time series of exflagellation centres formed by NF54 wildtype, 230^KO^, 48/45^KO^, and 48/45^comp^ microgametes. Time in seconds depicted in the top-right corner. Blue arrow for residual body of the microgamete; yellow arrow for flagellar microgamete; white asterisk for (newly) attached RBC; pink asterisk for newly attached macrogamete. Scale bar: 10 µm. **(B)** 5-95^th^ percentile boxplot for the quantification of the number of red blood cells per gamete in exflagellation centres. Number of biological replicates (Exp) and number of gametes (n) shown below. Statistical test: Kruskal-Wallis test with post-hoc Dunn’s multiple comparisons test. ns = non-significant; ****: *p* < 0.0001 **(C-D)** As in (A-B) but for 230^ΔCterm^ and 230^ΔD13/14^ gametes. Note that the NF54 control in (D) were independent from those in (B).

Since Pfs48/45 is necessary for membrane retention of Pfs230, it could be argued that the smaller exflagellation centres observed for 48/45^KO^ parasites are caused by loss of Pfs230 membrane retention. The two cryo-EM structures of Pfs230:Pfs48/45 complex derived from parasite lysates showed that the interface between Pfs230 and Pfs48/45 is primarily formed by the last two 6-Cys domains of Pfs230, domains 13 and 14, and the ±30 amino acid C-terminal peptide following Pfs230D14 (29, 30). Parasites that express the truncated versions of Pfs230 (230^trunc^ parasite lines) lacking either Pfs230D13-14 and the C-terminal peptide (230^ΔD13/14^) or just the C-terminal peptide (230^ΔCterm^) are unable to retain Pfs230 on the PPM (29, 30). When we induced gametogenesis *in vitro* in these parasite lines, we observed extensive exflagellation centre formation (**Fig 2C-D, Fig S4A, Supplementary Information 1**). 230^ΔCterm^ (x̃ = 8) and 230^ΔD13/14^ (x̃ = 8) formed larger exflagellation centres than wildtype NF54 parasites (x̃ = 5). Our findings thus demonstrate that Pfs230 expression is important for microgamete-RBC interactions but Pfs230 membrane retention is not.

In *P. berghei, pbs48/45* KO resulted in a complete loss of male-female interactions (33, 36). While exploring our exflagellation dataset, we occasionally observed NF54 microgamete-macrogamete pairs: 23 microgametes attached to at least 1 macrogamete in 588 observed microgametes (3.9 %) (**Fig S4D**). Although the numbers are too small for meaningful statistical analysis, we observed similar numbers of male-female interactions for 230^KO^ (n=22/384; 5.7%) and 48/45^KO^ (n=31/354, 9.0%) parasites, suggesting that unlike their *P. berghei* orthologues, Pfs48/45 and Pfs230 are not essential for the interaction between male and female gametes.

### Antibody binding to Pfs48/45 or Pfs230 can affect exflagellation centre size

Given the importance of Pfs230 and Pfs48/45 for microgamete-RBC interactions, we were interested to determine whether antibody binding to either of these two proteins could influence these interactions. Dietrich and colleagues have previously shown that one antibody (LMIV230-01) and two nanobodies (F5, F10), all targeting Pfs230D1 and demonstrating TRA, prevented exflagellation centre formation (39) but it is unclear whether this can be extrapolated to antibodies targeting other domains of the Pfs230:Pfs48/45 complex. We therefore selected a set of recombinantly expressed fragments of antigen-binding (Fabs) covering a variety of antibody epitopes on the Pfs230:Pfs48/45 complex, prioritizing antibodies with high TRA (**Fig 3A, Table S1**). We chose to use Fab fragments instead of full-length IgGs to prevent antibody-based clustering leading to gamete agglutination (40). We exposed stage V gametocytes to a high concentration of Fabs (100 µg/ml) that was greater than the concentration needed functional activity of (most of) the corresponding antibodies (**Table S1**). After inducing gametogenesis in the presence of these Fabs, we quantified the number of RBCs per exflagellation centre. Most Fab fragments did not affect the number of RBCs per exflagellation centre (**Fig 3B, Table S1, Supplementary Information 1**). Two α-Pfs230 Fabs affected the number of RBCs per exflagellation centre; LMIV230-01 significantly decreased exflagellation centre size in line with previous findings, while Pfs230D4-targeting 2A2 increased exflagellation centre size. Of the α-Pfs48/45 Fabs, only RUPA-46 (targeting Pfs48/45D1) strongly inhibited RBC attachment (x̃ = 0). Incubation with RUPA-58, targeting another epitope on Pfs48/45D1, induced significantly larger exflagellation centres, similar to 230^trunc^ parasite lines, which corroborates previous findings that RUPA-58 Fabs induce near complete shedding of Pfs230 from female gamete surfaces (29). Interestingly, also all tested Pfs48/45D3-1b Fabs induced the formation of larger exflagellation centres, while these antibodies are unable to remove Pfs230 from parasite membranes (29). Overall, we show that a subset of Pfs230 and Pfs48/45 antibodies can modulate exflagellation centre size, either decreasing or increasing exflagellation centre size.

**Fig 3:**
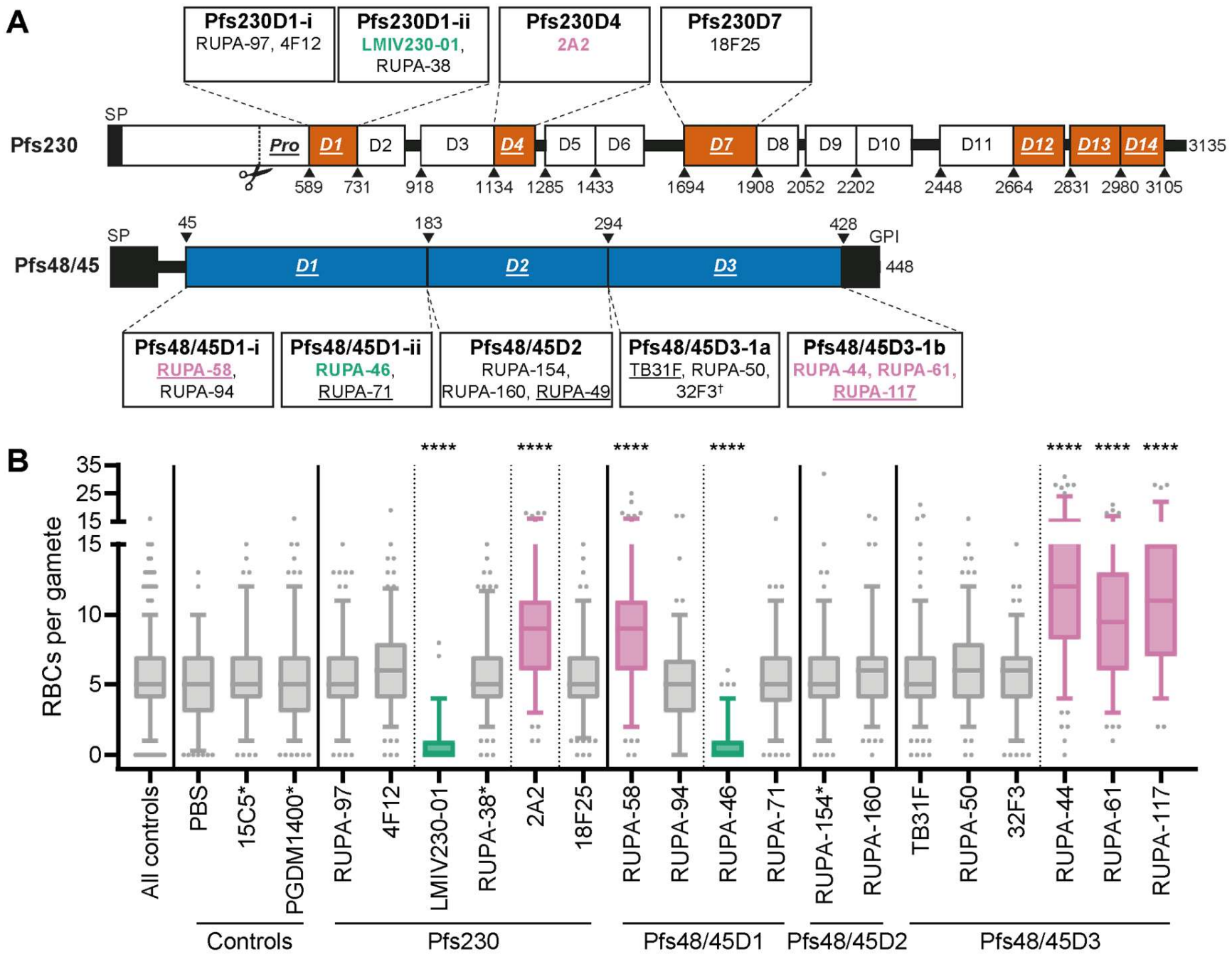
P**f**s230 **and Pfs48/45 targeting antibodies can alter exflagellation centre size of wildtype NF54 microgametes. (A)** Schematic domain overview of Pfs230 (top) and Pfs48/45 (bottom), and the target epitopes of the selected antibodies. 6-Cys domains that have been shown to induce transmission-blocking antibodies are depicted in a different colour. Antibody names are coloured according to observed phenotype in (B). Underlined antibodies were used for standard membrane feeding assays in Figure 4. **(B)** 5-95^th^ percentile boxplot of the number of RBCs per exflagellation centre of NF54 exposed to 100 µg/ml Fab fragment. PGDM1400 (α-HIV envelope protein), 15C5 (α-Pfs230D1 targeting an inaccessible epitope) and PBS were used as negative controls. Antibodies indicated with an asterisk show no transmission-reducing activity in standard membrane feeding assays (antibody concentration leading to at least 80% TRA ≥ 100 µg/ml; Table S1). Data are from three independent biological experiments, with minimally 90 microgametes analysed (Table S1). Statistical test: a Kruskal-Wallis test with post-hoc Dunn’s multiple comparison test, comparing to the combined negative controls, only significant comparisons are shown. **** = p<0.0001.

### Pfs230 and Pfs48/45 are essential for efficient mosquito infection

Having established that Pfs48/45 and Pfs230 play a role during exflagellation centre formation, we determined the effect of their ablation on mosquito infection. First, we confirmed the original phenotypes of 230Δ1 and 4845KoF1 parasite lines in standard membrane feeding assays (SMFAs) (31, 33), which showed an approximate 90% reduction and an almost complete loss of oocyst formation compared to wildtype, respectively (**Fig S5A-B**). Next, we tested our stable 48/45^KO^ parasites and found that these showed almost complete inability to infect mosquitoes (**Fig 4A, Supplementary Information 2**). In six out of seven feeding assays, no oocyst formation was observed; in the seventh experiment we found a single oocyst in three out of twenty mosquitoes (prevalence of infected mosquitoes across all feeds: 2.1%). We did not observe ookinete formation for 48/45^KO^ parasites in the mosquito blood bolus one day post infection, while we readily observed ookinetes or advanced developmental stages thereof for NF54-infected mosquitoes (**Fig S5C**). In contrast, 48/45^comp^ parasites infected mosquitoes with oocyst intensities similar to wildtype NF54 (**Fig 4A**). Pfs48/45 is thus necessary for efficient ookinete and oocyst formation.

**Fig 4:**
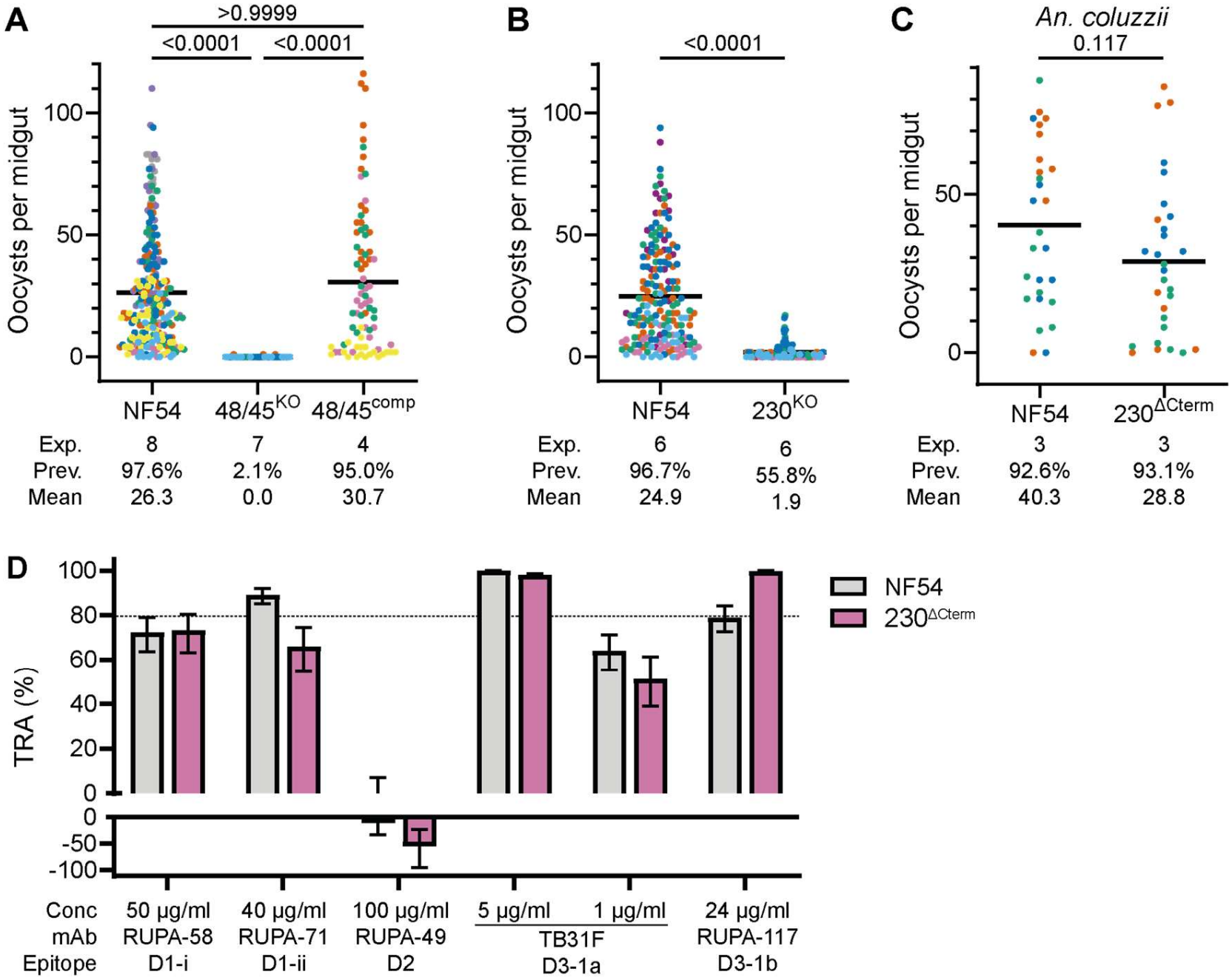
P**f**s48**/45 and Pfs230 are important for efficient infection of *Anopheles* mosquitoes. (A-B)** Standard Membrane Feeding Assays for 48/45^KO^ and 48/45^comp^ (A) or 230^KO^ (B) gametocytes using *An. stephensi* mosquitoes. Each dot represents an individual mosquito midgut, with colours indicating matching experiments (nine independent feeding experiments overall, with matching NF54 controls). Number of experiments (Exp.), oocyst prevalence, i.e. % of mosquitoes with ≥ 1 oocyst (Prev.), and mean number of oocysts are shown below. Statistics: Kruskal-Wallis test with Dunn’s multiple comparisons test (A) or Mann-Whitney Test (B). Please note that some of the results for NF54 controls are shared between figure 4A and 4B; see Supplementary Information 2. **(C)** Number of oocysts formed when feeding 230^ΔCterm^ parasites to African mosquito species *An. coluzzii*. Statistics: Mann-Whitney Test. **(D)** Transmission-reducing activity (TRA) of different mAbs, targeting a range of α-Pfs48/45 epitopes, on NF54 wildtype and 230^ΔCterm^ parasites. Shown are the mean TRA with a 95% confidence interval, calculated from two independent mosquito infections. TRA was calculated using a mixed-effect negative binomial regression model that accounts for correlation between mosquito observations from the same feeding experiment (76).

230^KO^ parasites were more often able to establish a mosquito infection than 48/45^KO^ parasites (average prevalence: 55.8%, range: 10% - 100%), but the oocyst intensity was consistently lower with an average 92% decrease compared to NF54 wildtype (range: 84% - 98%) (**Fig 4B**). Using diagnostic PCR, we confirmed that the oocysts observed for 230^KO^ were free of wildtype *pfs230* genomic DNA (**Fig S5D**). Together, these data from stable KO lines show that both Pfs230 and Pfs48/45 play an important role during human-to-mosquito malaria transmission, albeit to different extents.

### Pfs230 membrane retention can modulate α-Pfs48/45 antibody activity

The 230^trunc^ parasite lines allow us to study the effect of loss of Pfs230 membrane retention without affecting Pfs48/45 function. We previously observed that our 230^ΔCterm^ or 230^ΔD13/14^ parasite lines are able to infect *An. stephensi* mosquitoes with similar oocyst intensities as wildtype parasites (29). Due to the loss of Pfs230 membrane retention, 230^ΔCterm^ parasites were protected from the transmission-reducing activity of α-Pfs230 monoclonal antibody (mAb) 2A2 in *An. stephensi* mosquitoes. These results raise the question why Pfs230 is retained on the PPM, when this is non-essential for its function during transmission while it makes the parasites vulnerable to Pfs230 antibodies that can be acquired through naturally acquired immunity (41–43). Possibly, Pfs230 membrane retention is advantageous in conditions more similar to field settings than our optimized experimental SMFA conditions; it may, for instance, be advantageous in other mosquito species or when naturally acquired anti-Pfs48/45 antibodies are present. For example, Pfs47, another 6-Cys protein that is a paralogue of Pfs48/45, was previously shown to be essential for the infection of mosquitoes from the *Anopheles gambiae* complex but not the Asian *An. stephensi* mosquitoes (44). Therefore, we first investigated whether *pfs230* truncation is detrimental for infection of *Anopheles coluzzii* (previously, *Anopheles gambiae* M form), an African mosquito species that could be the natural host of the West-African NF54 *P. falciparum* strain. Similar to what we previously observed for *An. stephensi* infections, we observed robust *An. coluzzii* infections with 230^ΔCterm^ parasites in three independent experiments (**Fig 4C**). This suggests that Pfs230 membrane retention is not essential for parasites to infect African *An. coluzzii* mosquitoes.

Next, we investigated whether Pfs230 membrane retention alters transmission-reducing immunity targeted against Pfs48/45, for example by sterically occluding potent epitopes. We selected mAbs from all major potent Pfs48/45 epitopes in D1 and D3 (**Fig 3A**) and tested these mAbs in SMFA experiments using concentrations that would not yield saturated TRA. We also selected RUPA-49 to represent the large set of α-Pfs48/45 antibodies that target Pfs48/45D2 but show no TRA against NF54 parasites (45). While the Pfs48/45D2-targeting RUPA-49 remained inactive against 230^ΔCterm^, the representative antibodies targeting Pfs48/45D1 and Pfs48/45D3 all retained TRA in 230^ΔCterm^ infections (**Fig 4D**). For some of these active mAbs, we observed subtle differences in antibody-mediated TRA. For example, Pfs48/45D1-ii targeting RUPA-71 was less active against 230^ΔCterm^ parasites (TRA: 66% (95% CI: 55 – 75%)) compared to wildtype (TRA: 89% (85 – 92%)). In contrast, α-Pfs48/45D3-1b RUPA-117 nearly completely blocked 230^ΔCterm^ infections at 24 µg/ml (TRA: 100% (99 – 100%)), but showed incomplete TRA against NF54 (TRA: 79% (73 – 84%)). Although it is unclear whether these trends can be extrapolated to other antibodies targeting the same epitopes, these findings suggest that Pfs230 binding can influence to some extent the activity of anti-Pfs48/45 antibodies.

### Pfs48/45 and Pfs230 have distinct sex-specific functions

Finally, we performed crossing experiments to determine whether the roles of both Pfs230 and Pfs48/45 are male-specific, as has been assumed based on their *P. berghei* orthologues. To this end, we generated parasite lines with gene deletions of *macrogamete-contributed factor essential for transmission* (*macfet*; Pf3D7_1241400; recently also dubbed *female development protein 1*) and *calcium dependent protein kinase 4* (*cdpk4*; PF3D7_0717500) (46, 47). *macfet* and *cdpk4* KO parasite lines were previously shown to produce non-transmissible female and male gametocytes, respectively (46–49). We created MACFET^KO^ and CDPK4^KO^ parasite lines by CRISPR-Cas9-based targeted replacement of the respective genes with a reporter cassette driving expression of mTurquoise2 (**Fig S6A-B**). The individual KO lines were unable to form oocysts in *An. stephensi* mosquitoes. However, if a mixture of the two KOs is fed to mosquitoes (*i.e.* fertile male MACFET^KO^ gametes mixed with fertile female CDPK4^KO^ gametes), a wildtype-like mosquito infection intensity is obtained (**Fig 5A**).

**Fig 5:**
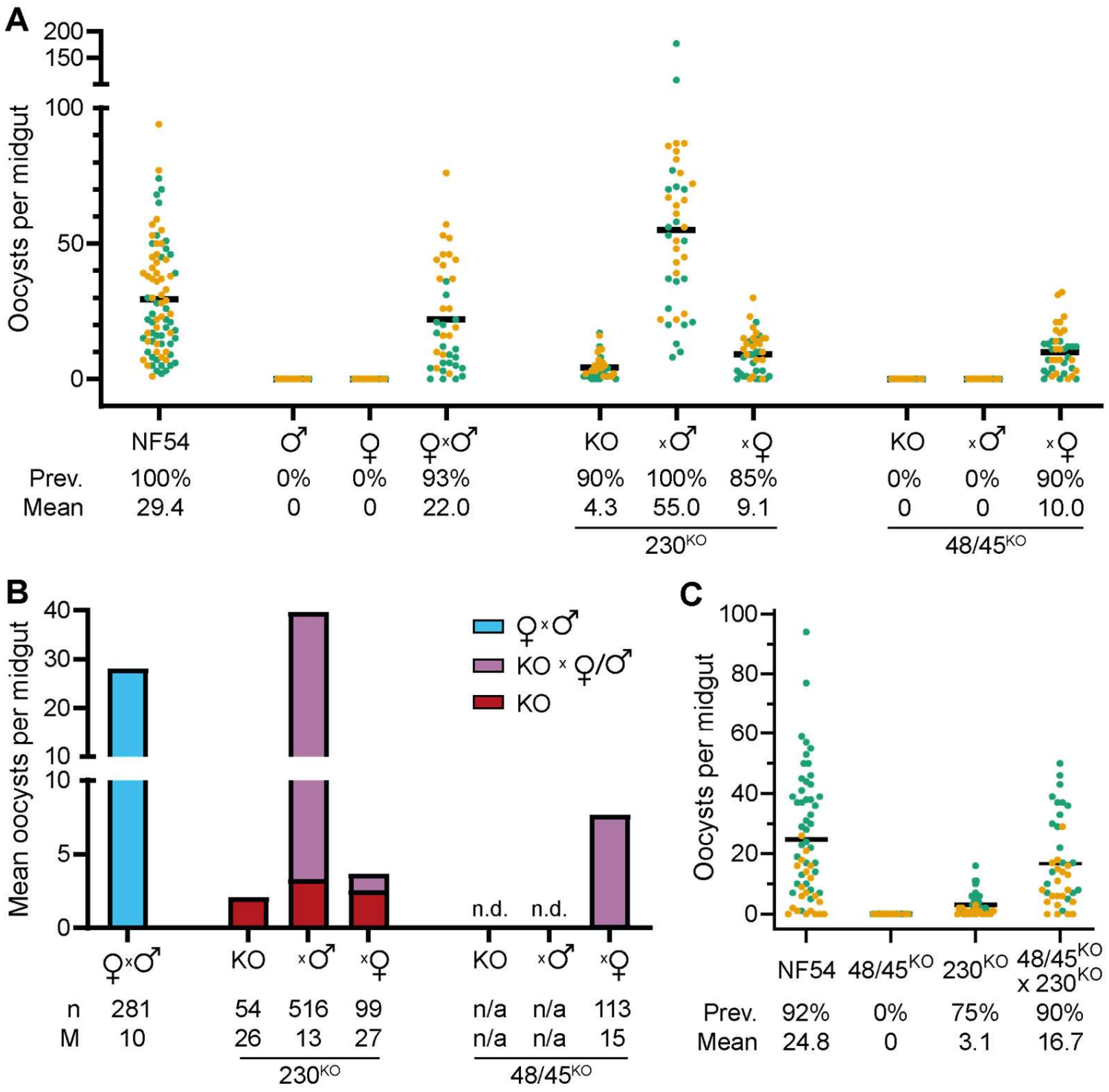
P**f**s230 **and Pfs48/45 have distinct sex-specific functions. (A)** Standard Membrane Feeding Assay with genetic crosses. Shown are the number of oocysts per individual *An. stephensi* midgut. 230^KO^ or 48/45^KO^ parasites were crossed with male (MACFET^KO^) or female (CDPK4^KO^) parasites. Each dot represents an individual mosquito midgut, with colours indicating two independent feeds. Oocyst prevalence, i.e. % of mosquitoes with ≥ 1 oocyst (Prev.), and mean number of oocysts are shown below. Please note that some of the results for the NF54, 48/45^KO^ and 230^KO^ controls are also part of the aggregated data in Figure 4; see Supplementary Information 2. **(B)** Average number of oocysts per midgut that arose from homozygous or heterozygous fertilisation events, as determined by fluorescence microscopy. mCherry signal represents an oocyst formed after a fertilisation event with at least one Pfs230^KO^ or Pfs48/48^KO^ parent gamete, mTurquoise signal represents an oocyst with at least one MACFET^KO^ or CDPK4^KO^ parent. Oocysts were scored as mTurquoise^+^/mCherry^-^ (arisen from a MACFET^KO^ x CDPK4^KO^ fertilisation event; blue), mTurquoise^+^/mCherry^+^ (heterozygous fertilisation event between KO and a MACFET^KO^ or CDPK4^KO^ gamete; purple), mTurquoise^-^/mCherry^+^ (homozygous fertilisation event between two KO gametes; red). Number of oocysts (n) and number of mosquito midguts (M) assessed are shown below. n.d.: not detected. **(C)** Number of oocysts produced in two independent crossing experiments between 230^KO^ and 48/45^KO^ parasites, as in (A).

We showed that 230^KO^ parasites had ∼90% reduced oocyst intensity compared to NF54 wildtype (**Fig 5A, Supplementary Information 2**). When crossing 230^KO^ with MACFET^KO^, healthy male parasites, a large increase in oocyst intensity (mean: 230^KO^: 4.3 vs 230^KO^ x MACFET^KO^: 55.0) was observed, demonstrating that male fertility is dramatically impaired in 230^KO^ parasites. A much smaller increase in oocyst intensity was observed for the 230^KO^ x CDPK4^KO^ (healthy females) cross (**Fig 5A**). We further analysed the parentage of the oocysts using the integrated mCherry (48/45^KO^ and 230^KO^) and mTurquoise2 (MACFET^KO^ and CDPK4^KO^) fluorescent markers. The additional oocysts observed in the 230^KO^ x MACFET^KO^ (healthy male) cross mostly consisted of double positive oocysts, which thus arose from heterozygous fertilisation events between 230^KO^ macrogametes and MACFET^KO^ microgametes (**Fig 5B, Fig S7A**). The small increase in oocysts when crossing the 230^KO^ x CDPK4^KO^ (healthy female) mostly consists of heterozygous fertilisation events and can therefore be explained by an increase in the number of female parasites available for mating (230^KO^ and CDPK4^KO^). Together, these data suggest that the decrease in oocyst formation observed for 230^KO^ is caused by a decrease in fertility of male parasites, while 230^KO^ females remain fully fertile.

In the case of Pfs48/45, no oocysts were observed after feeding 48/45^KO^ parasites only, nor when 48/45^KO^ parasites were mixed with healthy male MACFET^KO^ parasites (Fig 5A). In contrast, oocyst formation did occur when 48/45^KO^ parasites were fed together with healthy female CDPK4^KO^ parasites, albeit not with the same oocyst intensity observed for the MACFET^KO^ x CDPK4^KO^ cross (**Fig 5A**). We confirmed by microscopy that the vast majority of the produced oocysts in the 48/45^KO^ x CDPK4^KO^ cross expressed both mCherry and mTurquoise2, providing evidence that these are the product of a heterozygous fertilisation event (**Fig 5B, Fig S7A**). Combined, these experiments show that male 48/45^KO^ microgamete are still able to fertilize healthy female parasites but that female 48/45^KO^ macrogametes are (near) completely infertile.

These crossing experiments show that deletion of *pfs230* leads to infertile male microgametes, but deletion of *pfs48/45* leads to infertile female macrogametes. To demonstrate that the KOs indeed produce fertile gametocytes of opposite sex, we conducted a crossing experiment in which we mixed 48/45^KO^ x 230^KO^ parasites and fed these to mosquitoes. The number of oocysts when the lines were mixed dramatically increased compared to either individual KO parasite lines (**Fig 5C**). Since both 230^KO^ and 48/45^KO^ parasites express mCherry, we were unable to check the origin of the oocysts by microscopy. However, we could show that the produced midgut oocysts contained both 230^KO^ and 48/45^KO^ genomic DNA which would be in line with heterozygous fertilisation events in which 48/45^KO^ males fertilize 230^KO^ females (**Fig S7B**). Overall, these crossing experiments suggest that Pfs230 and Pfs48/45 are essential for the fertility of opposite gametocyte sexes.

## Discussion

The molecular function of the Pfs230:Pfs48/45 complex remains poorly understood, despite its clinical relevance as the main target for malaria TBV development. By dissecting the phenotypes of 230^KO^, 48/45^KO^, and 230^trunc^ parasite lines, we demonstrated that Pfs48/45 and Pfs230 have distinct roles during exflagellation centre formation and mosquito infection (**Fig 6**). While previous studies demonstrated that Pfs230 is important for exflagellation centre formation and mosquito infection, we show that Pfs230 does not need to be surface-bound to fulfil its function. Our crossing experiments with parasite lines that produce only fertile males or females further provide evidence that Pfs230 and Pfs48/45 are important for male and female fertility, respectively. Pfs230 and Pfs48/45 thus have distinct sex-specific functions despite forming a complex in both sexes, rectifying a long-standing hypothesis that both are only important for male microgametes.

**Fig 6:**
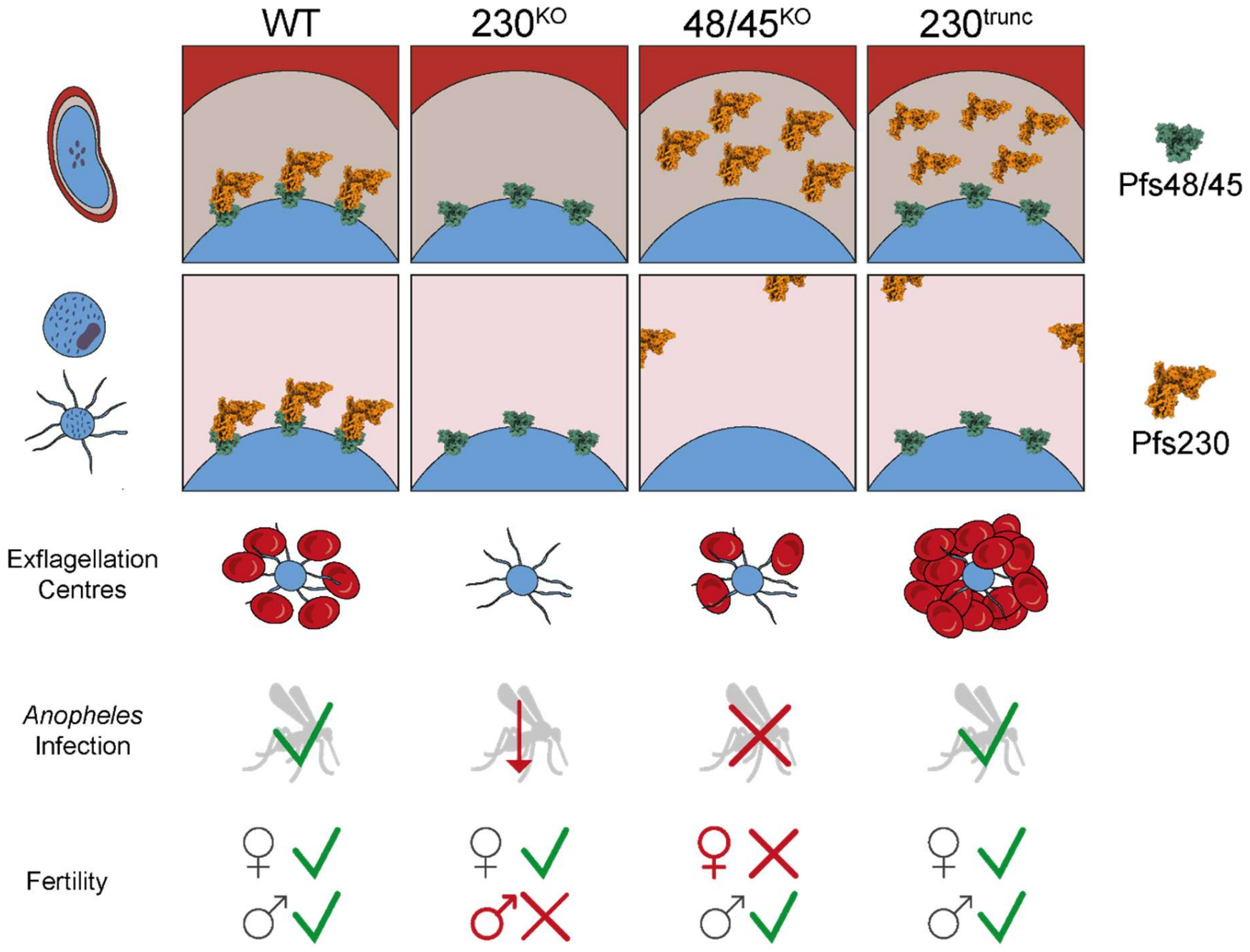
G**r**aphical **summary of the characterization of 230^KO^, 48/45^KO^ and 230^trunc^ parasites.** Protein localization in gametocytes (top row) and in gametes (second row), exflagellation centre size, *Anopheles* mosquito infection rates, and sex-specific fertility are shown.

Seminal work showed that both Pfs230 and Pfs48/45 are important during oocyst formation, although gene deletions led to different mosquito transmission phenotypes: a stark decrease in oocyst intensity for *pfs230* (31), compared to a near absolute reduction of oocyst prevalence for *pfs48/45* (33). We confirmed these findings using newly generated stable 230^KO^ and 48/45^KO^ lines, and took a closer look at the role of Pfs48/45 during exflagellation centre formation. Templeton *et al.* previously showed that exflagellation centre formation is dependent on the availability of sialic acid and glycophorin A on the RBC surface and provided preliminary data suggesting that loss of these interactions decreases oocyst formation (12). However, the exact function of exflagellation centres during mosquito infection remains unclear. We hypothesize that exflagellation centre formation could be a biologically relevant artefact of the conditions of the *in vitro* exflagellation centre formation assay in which detached RBCs are present in a monolayer and grabbed by male gametes that may still be attached to the basal body. This differs substantially from the physical conditions in a bloodmeal in the *Anopheles* midgut, where plasma secretion leads to a three-dimensional environment of densely packed RBCs (50). Possibly, microgamete-RBC interactions are necessary for the male parasites to efficiently travel through this packed mosquito bloodmeal, contributing to their remarkable ability to locate and fertilize a female gamete in this crowded environment (2). Alternatively, microgamete-RBC interaction might activate microgametes via *e.g.* changes in protein conformation or protein secretion that are required to enable successful fertilisation, similar to sperm capacitation in mammals (51). Other genes that were found to be essential for microgamete-RBC interaction, such as *pfs230p* (Pf3D7_0208900), *Plasmodium yoelii pseudokinase 1* (PY17X_1220300), and *P. berghei lactate dehydrogenase 2* (PBANKA_1340400) all led to similar decreases in oocyst formation as for 230^KO^ parasites (52–54). Therefore, it is tempting to speculate that the stark decrease of male fertility in 230^KO^ parasites is caused by this loss of RBC-microgamete interaction. Future studies should investigate the role of microgamete-RBC interactions during *P. falciparum* fertilisation in the mosquito midgut.

Although Pfs230 is important for exflagellation centre formation, Pfs230 cannot be the (sole) protein that forms the physical link between the microgamete and the RBC during exflagellation centre formation, since 230^trunc^ parasites are still able to form exflagellation centres. Instead, the enlarged exflagellation centres of 230^trunc^ parasites point towards a regulatory function of membrane-bound Pfs230 during these interactions. The increased exflagellation centre size of 230^trunc^ parasites had no detrimental effect on our laboratory *An. stephensi* and *An. coluzzii* mosquito infections, but it remains unclear what the effect is in field settings. The truncated version of Pfs230, which is still able to perform its function during exflagellation centre formation, is produced in 230^trunc^ gametocytes as a soluble protein present inside the parasitophorous vacuole (29), which is released into the surrounding environment upon gametogenesis. The essential function of Pfs230 therefore either takes place before gametogenesis and rupture of the PVM (when truncated Pfs230 is present in high concentrations in the vacuole), and/or Pfs230 can perform its function as a soluble protein in the bloodmeal environment surrounding the microgamete. The latter interpretation is supported by the observation that binding of Fab LMIV230-01 disrupts the Pfs230 function during exflagellation centre formation, which can only occur after the gamete has egressed from its surrounding RBC.

Besides Pfs230, Pfs48/45 also plays a role in microgamete-RBC interactions with 48/45^KO^ microgametes forming smaller exflagellation centres. This phenotype is not caused by the loss of Pfs230 membrane retention, since 230^trunc^ parasites do not show smaller exflagellation centres. The notion that Pfs48/45 has a function during microgamete-RBC interaction is further corroborated by our observation that the α-Pfs48/45D1 Fab RUPA-46 reduces exflagellation centre size. The smaller exflagellation centres may explain the lower oocyst numbers when we crossed the 48/45^KO^ microgametes with the CDPK4^KO^ macrogametes, suggesting that male 48/45^KO^ gametes might be less fertile. Interestingly, antibody binding to epitope Pfs48/45D3-1b, including RUPA-44, consistently resulted in the formation of larger exflagellation centres as observed for Pfs230^trunc^ parasites that lack surface-bound Pfs230. However, the larger exflagellation centre size cannot be explained by RUPA-44 binding, since it does not disrupt the Pfs230:Pfs48/45 complex, as evidenced by the cryo-EM structure of Pfs230:Pfs48/45 complex bound to RUPA-44 (29).

Next to the effect on exflagellation centres, ablation of Pfs48/45 expression leads to completely infertile female parasites, via a yet unknown mechanism. We repeatedly observed a close interaction between female and male 48/45^KO^ gametes, in contrast to previous results obtained after gene deletion of the *P. berghei* orthologue (33, 36). These observations suggest that Pfs48/45 is not involved in male-female interactions, but has a later function, during fusion of the gamete pair or directly following zygote formation. Pfs48/45 targeted antibodies block parasite transmission independent from complement (55), unlike most known α-Pfs230 antibodies (56). α-Pfs48/45 antibodies might thus function by disrupting binding to an interaction partner of Pfs48/45, other than Pfs230 (29). Future studies should aim to identify this interaction partner, which may be the key to understanding the role of Pfs48/45 in parasite fertilisation.

While studies on *P. berghei* have been instrumental for our understanding of *Plasmodium* transmission biology, our present study highlights key differences in the biology of Pfs230:Pfs48/45 and Pbs230:Pbs48/45. Discrepancies between the two *Plasmodium* species were also seen for other fertilisation proteins from the 6-Cys family involved in gamete fertilisation, including Pfs230p (dispensable in *P. berghei* vs. essential in *P. falciparum* (35, 53)) and Pfs47 (essential in *P. berghei* vs. dispensable in *P. falciparum* for *An. stephensi* infections (35, 44, 57)). Therefore, our work emphasizes that functional extrapolations from *P. berghei* orthologues for specific *P. falciparum* genes during parasite fertilisation should be interpreted with caution. An important reason that it remains attractive to perform *P. berghei* transmission studies is that *in vitro* zygote and ookinete formation remain highly ineffective for *P. falciparum* (58, 59), hampering functional studies on microgamete-macrogamete interaction and subsequent fusion in this human malaria species. We are hopeful that studies that unravel the missing factors required for *in vitro P. falciparum* fertilisation would facilitate future work on the exact molecular function of Pfs230 and Pfs48/45.

Our findings may have implications for TBV development. Most current TBV candidates target only a single parasite antigen. Mathematical modelling has suggested that interventions targeting only a single parasite sex like Pfs230-based TBVs might result in an evolutionary change in sex ratio allocation and gametocyte induction (60), possibly creating opportunities for escape of vaccine-induced TRA in a target-agnostic manner. However, this notion goes beyond the observation that most Pfs230-targeting antibodies function by inducing the complement cascade leading to gamete lysis (56), and that Pfs230-targeting vaccines will therefore also target the Pfs230-expressing female parasites. Nevertheless, our observation that Pfs230 and Pfs48/45 are important for opposite sexes strongly suggests that the two proteins have two distinct functions. Multi-component vaccines that simultaneously target both Pfs230 and Pfs48/45, like ProC6C (22, 25) and STAC (24), might therefore provide added resilience against immune evasion via genetic drift, analogous to how antimalarial combination therapies against multiple proteins are more refractory to development of drug resistance (61). Overall, our work improved the understanding of the molecular function of two antigens of vaccine candidates that might be implemented as components of multistage malaria vaccines in the foreseeable future. We think that a deeper molecular understanding of *P. falciparum* fertilisation biology and particularly the role of the Pfs230:Pfs48/45 complex therein will further support the development of next-generation malaria vaccines.

## Materials and Methods

### Plasmid construction

To generate the CRISPR-Cas9 guide plasmids suitable for complementation, we used the previously described pRF277 plasmid, containing expression cassettes for CRISPR-Cas9, a guide-RNA, and the positive/negative selection marker hDHFR-scFcy1-ScFur1 (62). To create the guide plasmids, a set of reverse complemented guide-encoding nucleotides (Table S2) was treated with T4 polynucleotide kinase, annealed, and ligated into a BbsI-digested pRF277.

The backbones of the Homology Directed Repair (HDR) template for 230^KO^ and 48/45^KO^ were based on the in-house pCK2A plasmid, which contains a pBAT backbone (63) carrying an *mCherry* gene under the expression of the *Pf*H2B promoter (PF3D7_1105100) and a *P. berghei* bi-directional 3’UTR (PBANKA_142660) (64). All homology regions (HR) were PCR amplified from NF54 genomic DNA (Table S2). A CRISPR-Cas9 guide-<u>PAM</u> sequence based on *gfp* gene (5’-AAAGGAGAAGAACTTTTCAC<u>CGG</u>-3’), which we previously observed to be highly efficient for genome editing, was inserted in the overhang of the 3’HR FW primer to allow for easier complementation. The 5’ and 3’HR were inserted in the pCK2a backbone using respectively HindIII-SacI and NcoI-EcoRI restriction-ligation cloning. The backbone of the 48/45^comp^ HDR template (pRF738) was created by inserting a LacZ operon, PCR amplified from pUC19 (NEB), into the pGGAselect (NEB) backbone using XhoI-NotI based restriction-ligation cloning. Afterwards, an amplicon containing both homology arms and the *pfs48/45* gene was integrated in pRF738 using NEBridge Golden Gate Assembly Kit (BsaI-HFv2). The MACFET^KO^ and CDPK4^KO^ HDR templates were based on the in-house pTK backbone, which was derived from pCK2a by replacing the original *mCherry* gene with *mTurquoise2* (65), which was ordered as a custom linear dsDNA fragment (GeneArt). 5’HR and 3’HR were amplified from NF54 genomic DNA and inserted into the backbone using HindIII-SacI and NcoI-NgoMIV restriction-ligation cloning, respectively.

All cloning enzymes were acquired via New England Biolabs, except for the PCR enzyme Primestar® GXL DNA polymerase (Takara Bio). Sequences were confirmed by Oxford Nanopore Technology-based whole plasmid sequencing (Plasmidsaurus).

### *Plasmodium falciparum* culturing and genetic modification

The establishment of NF54 (66), 48/45KoF1 (33), 230Δ1 (34), 230^ΔD13/14^, and 230^ΔCterm^ (29) were described elsewhere. The identities of the cultures were confirmed by western blotting and/or diagnostic PCR. After thawing, asexual *P. falciparum* cultures were kept at 37 °C under malaria gas atmosphere (3% O_2_, 4% CO_2_). Parasites were maintained in complete medium (RPMI1640 (Gibco) supplemented with 25 mM HEPES, 333 µM hypoxanthine, 25 mM NaHCO_3_, and 10% human type A serum) and 5% O^+^ human RBCs (Sanquin, The Netherlands).

To induce gametocytogenesis, a 1% early trophozoite culture (approximately 24 h post invasion) was cultured with AlbuMAX medium (RPMI1640 supplemented with 25 mM HEPES, 333 µM hypoxanthine, 25 mM NaHCO_3_, and 0.5% AlbuMAX-II (Gibco, #11021-045)) for 36 h with media changes every 12 h (67, 68). Afterwards, cultures were maintained in complete medium with medium changes every 12 h. To inhibit asexual growth, gametocyte cultures were maintained in the presence of 20 units/mL heparin (Sigma, #H3393) from day 4-8 post induction.

To generate mutant parasite lines, 80 µg of linearized HDR plasmid was co-transfected with 80 µg of CRISPR-Cas9 guide plasmid by ring-stage transfection as described previously (69, 70). Briefly, plasmids were dissolved in cytomix (10 mM K_2_HPO_4_/KH_2_PO_4_ pH 7.6, 120 mM KCl, 0.15 mM CaCl_2_, 5 mM MgCl_2_, 25 mM HEPES, 2 mM EDTA) and mixed with a 3% ring-stage NF54 (48/45^KO^, 230^KO^, MACFET^KO^, CDPK4^KO^) or 48/45^KO^ (48/45^comp^) culture. To be able to re-transfect 48/45^KO^, possibly left-over episomal *pfs48/*45-targeting guide plasmid was removed by exposing the 48/45^KO^ culture to 1 µM 5’-fluorocytosine for four days. Four h after electroporation (310 V, 950 µF), mutant parasites were selected using 2.5 nM WR99210 (Jacobus Pharmaceuticals) for five days. Following recovery from selection, isogenic populations from mutant parasites were obtained by FACS sorting 250 cells with a Cytoflex SRT Benchtop Cell Sorter (Beckman Coulter), using the integrated fluorescent markers mCherry (48/45^KO^, 230^KO^) and mTurquoise2 (MACFET^KO^, CDPK4^KO^). To create an isogenic population for 48/45^comp^, the pre-sorted culture was first stained with 0.1 µg/mL Rhodamine123 for 15 min, washed, and 250 cells that were Rhodamine123-positive and mCherry-negative were selected by FACS. Successful integration and absence of wildtype parasites was confirmed by diagnostic PCR (Table S2).

### Exflagellation assay

To determine the number of red blood cells interacting with a microgamete for 230^KO^, 48/45^KO^, and 48/45^comp^, an exflagellation assay was set up in an Ibidi 8-well µ-slide. Since the number of attached RBCs to an exflagellation centre is dependent on the RBC density, the number of RBC was normalized at 2×10^6^ RBCs per Ibidi µ-well. A corresponding amount of day 12 heparin-treated stage V gametocyte cultures was mixed with room-temperature complete medium supplemented with 100 µM xanthurenic acid to a total volume of 200 µl. The Ibidi-chamber was then transferred to an Axio Observer 7 Inverted LED microscope at RT, equipped with a Colibri 7 LED source and Axiocam 705 Mono (Zeiss). Between 12 to 20 min after gametogenesis induction, images were taken with a 40x oil objective of random fields of view containing exflagellation centres. A timelapse of 10-20 brightfield images was taken with 0.5 second intervals. Afterwards, the number of RBCs attaching to a single microgamete was manually counted by comparing the timelapse images in FIJI (version 1.54p, (71)).

The much larger size of 230^trunc^ exflagellation centres prevented an accurate estimate of the number of (mostly overlapping and heavily deformed) RBCs in Ibidi chambers. Instead, day 12 heparin-treated stage V gametocytes were mixed in a 1:1 ratio exflagellation medium (complete medium supplemented with 200 µM xanthurenic acid, room temperature). 1×10^6^ RBCs were loaded in a Neubauer chamber that was placed in a humid chamber at room temperature. Between 12 to 20 min after gametogenesis induction, 10-20 brightfield images of random field containing exflagellation centres were taken with 0.5 second interval using a 40x air objective on a Zeiss Axio Scope A1 microscope equipped with an AxioCam ICc1 camera. Image times series were analysed as described above.

To study the effect of Fab binding on exflagellation centre formation, heparin-treated stage V NF54 gametocyte cultures were mixed 2:1:1 with complete medium supplemented with 400 µM xanthurenic acid and 400 µg/ml Fab fragment in PBS (final concentration: 100 µg/ml). Expression and purification of Fab fragments was described previously (29). This mixture was loaded on a Neubauer chamber and incubated in a humid chamber at room temperature. Between 15 to 18 min after induction of gametogenesis, random fields were selected for imaging as described above.

### Standard Membrane Feeding Assay (SMFA) and live ookinete and oocyst imaging

*An. stephensi* (Nijmegen Sind-Kasur strain (72)) and *An. coluzzii* (Ngousso strain (73, 74)) mosquitoes were reared at 30 °C and 27 °C, respectively, at 80% relative humidity under a 12 h:12 h light-dark cycle, with *ad libitum* access to 5% glucose water. After blood-feeding, mosquitoes were maintained at 26 °C independent of mosquito species.

Day 12 stage V gametocytes were added to the bloodmeal of *An. stephensi* or *An. coluzzii* mosquitoes as described previously (75). To be able to compare between different parasite lines, bloodmeals were normalized by adding 5×10^5^ stage V gametocytes to the 270 µl bloodmeal. For the crossing experiments, 10×10^5^ (CDPK4^KO^) or 5×10^5^ (all other parasite lines) gametocytes of both parasite lines were added to the bloodmeal.

To determine ookinete numbers, mosquitoes were dissected 22 h post infection. The blood boluses from 5 mosquitoes are pooled and the content was stained for 30 min at RT with anti-Pfs25 mAb 32F81, covalently coupled to Dylight488 fluorophore (ThermoFisher, #46402), in PBS with 0.05% Evans Blue. After washing in pure PBS, ookinete numbers were determined in a Neubauer chamber. To determine oocyst prevalence and intensity, mosquitoes were dissected on day 6-8 post infection and midguts were stained with mercurochrome. Oocysts were then counted by microscopy. For SMFAs containing antibodies, purified antibodies in PBS were mixed according to the specified concentrations with a bloodmeal containing fresh human RBCs, human serum containing active complement, and stage V gametocytes. TRA was calculated using a negative binominal regression model that was previously described (76).

To study crossing parentage (homozygote/heterozygote fertilisation events), mosquitoes from the crossing experiments were dissected on day 9 post infection. Midguts were placed in 8-well Ibidi µ-slides filled with 150 µl PBS. Midguts were allowed to settle for 15 min in the dark at 4 °C. Midguts were imaged using a Fluar 10x air objective on a Zeiss AxioObserver 7 microscope, equipped with an AxioCam 702. Samples were excited using a TL LED brightfield lamp, or a Lambda DG-5 xenon lamp using the following excitation filters (Chroma Techonlogy GmbH), dichroic mirrors (Zeiss) and emission filters (Zeiss): ET430/24x – FT455 – BP488/40 (mTurquoise2) and ET530/30x – FT560 – LP565 (mCherry). Oocysts could be recognized based on fluorescent signal from mTurquoise2 and/or mCherry expression and confirmed with brightfield imaging (oocyst wall and/or hemozoin crystals). Oocysts from crossing experiments were categorized as having a heterozygous (mTurquoise2 and mCherry positive) or homozygous (mCherry positive or mTurquoise2 positive) genotype based on the expression of the fluorescent markers. High autofluorescence of mosquito tissues in especially the mTurquoise2 channel, and differences in oocyst signal intensity depending on oocyst position and oocyst developmental stage, warrant some caution with interpreting the exact proportion of this heterozygous population. Therefore, counts were confirmed independently by a second, blinded researcher.

### DNA extraction and PCR analysis of midgut oocysts

Nine days after the infectious bloodmeal, five mosquitoes per condition were dissected and their midguts pooled. DNA was obtained by incubating midgut tissues overnight at 56 °C in oocyst lysis buffer (10 mM Tris-HCl pH 8.8, 100 mM NaCl, 25 mM EDTA, 0.5% N-lauroyl sarcosine, 1 mg/ml proteinase K), followed by phenol/chloroform/isoamyl alcohol (25:24:1) DNA extraction and isopropanol precipitation (77). The DNA pellet was dissolved in ultra-pure water and used as template for a semi-nested PCR (**Table S2**).

### Suspension Immunofluorescence Assay (SIFA)

For saponin-lysed gametocyte SIFAs, stage V gametocyte cultures were incubated for 15 min on ice in pre-cooled 0.06% saponin in PBS. For gamete SIFAs, heparin-treated stage V gametocyte cultures were spun down to remove culture medium. The gametocyte pellet was incubated in 10x pellet volume FCS for 1 h at room temperature while shaking. Both lysed gametocytes and activated gametes were washed three times in ice-cold PBS prior to staining.

Purified monoclonal antibodies for SIFA were labelled with LYNX Rapid Plus Dylight® 488 (Bio-Rad) or DyLight^TM^ 650 NHS Ester (ThermoFisher). Gametes or gametocytes were incubated on ice for 1 h in SIFA buffer (PBS and 0.5% FCS) containing 15 µg/mL α-Pfs25 mAb 32F81-DyLight650 and 15 µg/mL of either α-Pfs230 mAb 18F25-DyLight488 or α-Pfs48/45 mAb 45.1-DyLight488. Parasites were washed in ice-cold PBS, before being transferred to a pre-cooled Ibidi 8-well µ-slide. Parasites were allowed to settle at 4 °C, before being transferred to an Axio Observer 7 Inverted LED microscope with an Axiocam 705 mono camera (Zeiss). Images were taken on a 63x oil objective using the 475 nm, 630 nm (Colibri 7 LED source), and brightfield channel.

Images were analysed using FIJI (version 1.54p, (71)). A threshold mask was established based on the Pfs25 signal using the “default dark background” method. Afterwards, the mask was expanded by 4 pixels and particles smaller than 10 µm^2^ were excluded. This mask was then used to determine total sum of intensities for the α-Pfs230 or α-Pfs48/45 signal using the ROI manager tool.

### Western blot

Gametocyte samples were either obtained from intact gametocytes by Percoll purification, or after lysis with saponin. For Percoll purified gametocytes, a two-time concentrated culture of late-stage gametocytes (14 days post induction) was loaded on a pre-warmed 63% Percoll® (Cytivia) layer, and centrifuged at 1200xg without break for 20 min at 37 °C. The interphase containing gametocytes was collected, washed three times in pre-warmed PBS and flash frozen. To obtain saponin pellets, 14-day old gametocytes were incubated with a 10x pellet volume ice-cold 0.06% (w/v) saponin in PBS supplemented with 1x Complete™ Protease Inhibitor (PI) Cocktail (Roche) for 10 min. Saponin pellets were washed thrice in ice-cold PBS with 1x PI and flash frozen.

Pellets were resuspended in lysis buffer (10 mM Tris-HCl (pH 8.0), 150 mM NaCl, 1% (w/v) sodium deoxycholate, and 1x PI), and lysed for 15 min at RT. Lysates were cleared by centrifugation, mixed with 4x NuPAGE LDS buffer (ThermoFisher), and incubated for 15 min at 70 °C. For anti-Pfs230 western blots, samples were supplemented with 100 mM DTT before heated incubation. Protein samples were loaded on a 4-12% Bis-Tris SDS-PAGE gels (SurePAGE). Following electrophoresis, proteins were transferred to a 0.45 µm PVDF membrane (Bio-Rad) using the Trans-Blot Turbo transfer system (Bio-Rad). After blocking (3% BSA in PBS), western blots were incubated with primary (α-Pfs230: mouse serum raised against Pfs230D1 (300x, (78)); mouse α-Pfs48/45: 32F3 (5 µg/ml, (13)); or rabbit α-PfHSP70 (2000x, StressMArq Biosciences, SPC-186D)) and secondary antibodies (HRP-conjugated rabbit α-mouse (1:2000, Dako, P0260) or HRP-conjugated goat α-rabbit (1:2000, Dako, P0448) in PBS-T with 1% BSA. Western blots were developed with Clarity Western ECL substrate (Bio-Rad) and imaged using an ImageQuant^TM^ LAS4000 (GE Healthcare).

### Immunofluorescence microscopy

Stage V gametocytes were fixed on pre-warmed poly-L-lysine coated coverslips using 4% EM-grade paraformaldehyde and 0.0075% glutaraldehyde in PBS at 37 °C for 20 min. After permeabilization with 0.1% Triton X-100 in PBS, the coverslips were blocked with 3% BSA in PBS for 1 h at RT. Coverslips were then incubated for 1 h at RT with human α-Pfs230 RUPA55 and rat α-Pfs48/45 45.1 mAbs, which were diluted to 5 μg/mL in 1% BSA in PBS. Secondary antibodies (goat α-human conjugated to Alexa Fluor 488 (A11013), and chicken α-rat conjugated to Alexa Fluor 647 (A21472) (ThermoFisher)) were all diluted 1:500 in PBS supplemented with 1 μM DAPI. Coverslips were mounted using Fluoromount-G^TM^ Mounting Medium (ThermoFisher). Images were taken on a Zeiss LSM900 Airyscan confocal microscope using a 63x oil objective with 405, 488, and 633 nm laser excitation and an Electronically Switchable Illumination and Detection Model for transmitted light.

### Flow cytometry gamete binding assay

Female gametes were harvested from heparin-treated stage V gametocyte cultures. Gametocytes were resuspended in 10x pellet volume FCS and incubated at RT for 30 min while shaking. After centrifugation, cells were resuspended in PBS and placed on a layer of 12.4% Nycodenz (Serumwerk Bernburg), and centrifuged at 3,000xg without break for 30 min at 4 °C. The interphase layer, containing female gametes, was washed thrice with ice-cold PBS.

A V-bottom 96 well plate (Costar) was seeded with 50,000 female gametes. All gamete incubations and washes were performed at RT in PBS supplemented with 2% FCS and 0.02% sodium azide. Gametes were incubated for 1 h with 1 µg/mL PGDM1400 (α-HIV envelope (79)), RUPA-55 (α-Pfs230 (80)), or TB31F (α-Pfs48/45 (81)). Afterwards, gametes were stained using goat α-human Alexa Fluor 488 secondary antibody (Invitrogen, A11013, 1:200), 32F81-650DyLight (α-Pfs25, 5 µg/mL), and eBioscience^TM^ Fixable Viability Dye eFluor^TM^ 780 (Invitrogen, 1:1000). After staining, gametes were washed and resuspended in PBS. The fluorescence of > 2,000 gametes was measured using a CytoFLEX flow cytometer (Beckman Coulter). Data was analysed using FlowJo (BD, version v10.10.0). Only live, single-cell, Pfs25-positive gametes were considered in the analysis (gating is depicted in **Fig S3B**).

## Acknowledgements

We would like to thank Nick Proellochs, Wouter Graumans, Hester Vogelaar, Laura Pelser-Posthumus, Jolanda Klaassen, and Astrid Pouwelsen for assistance during parasite culture and mosquito rearing and dissections. We thank Sophia Hailemariam and Danton Ivanochko for assistance during the production of the Fab fragments and for discussions related to the work. Furthermore, we thank past and present members of the department of Medical Microbiology for fruitful discussions and input on the project. We thank Stéphanie Blandin for sharing the *An. coluzzii* mosquitoes that were originally colonised by IRD/OCEAC in Yaounde, Cameroon. We acknowledge the Radboudumc Technology Centres for Microscopy and Flow Cytometry for their support and use of their equipment.

This work was supported by a personal fellowship to ETB (Radboudumc Individual PhD grant, 2021), a VIDI grant from the Netherlands Organisation for Scientific Research to MMJ (fellowship number 192.061, https://doi.org/10.61686/FKIDE09534), and a Canada Research Chair to JPJ. The biosafety level 2 live imaging facility was established with financial support for acquisition of the Zeiss Axio Observer 7 Inverted LED microscope from the Dutch Research Council (NWO, grant number: OCENW.M.21.087 to TWAK, https://doi.org/10.61686/HHGJT46263) and for lab reconstruction from the Radboudumc department of Medical Microbiology.

