## Supplementary Figures and Tables for "Malaria vaccine candidates Pfs230 and Pfs48/45 have distinct sex-specific functions"

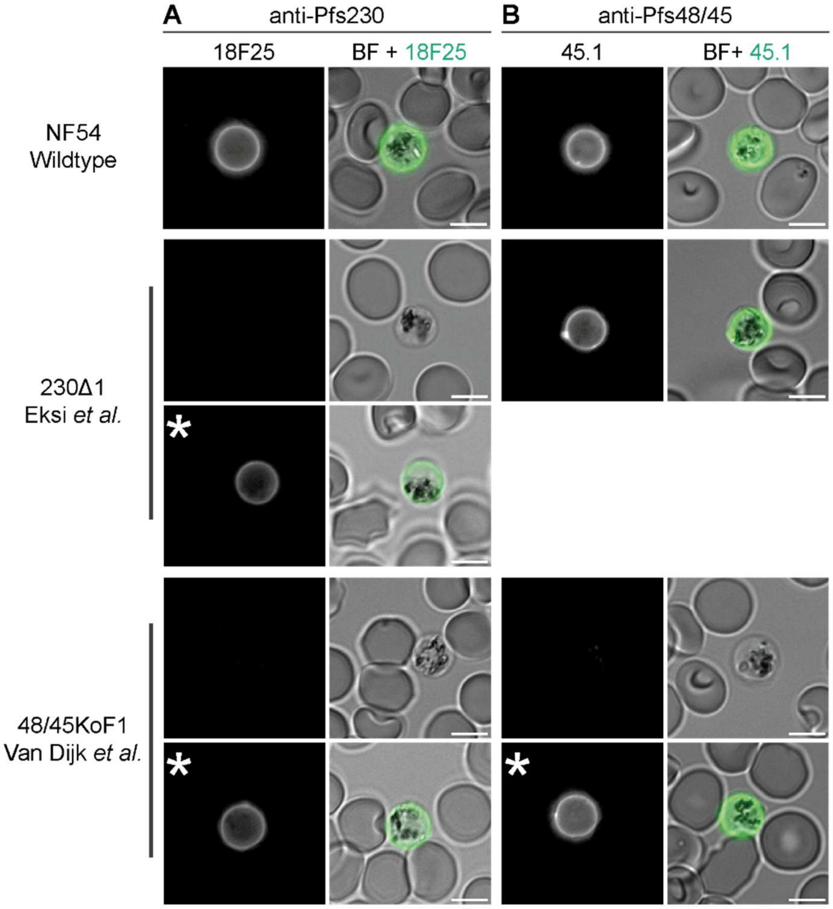


**Fig S1: Previously generated *pfs230* and *pfs48/45* KO parasite lines can revert to wildtype.** Representative images of suspension immunofluorescence microscopy of female gametes, stained with anti-Pfs230 mAb 18F25 (A) or anti-Pfs48/45 mAb 45.1 (B). Wildtype-like parasites (denoted by *) were observed for <10% of the population. Scale bars: 5 μm.

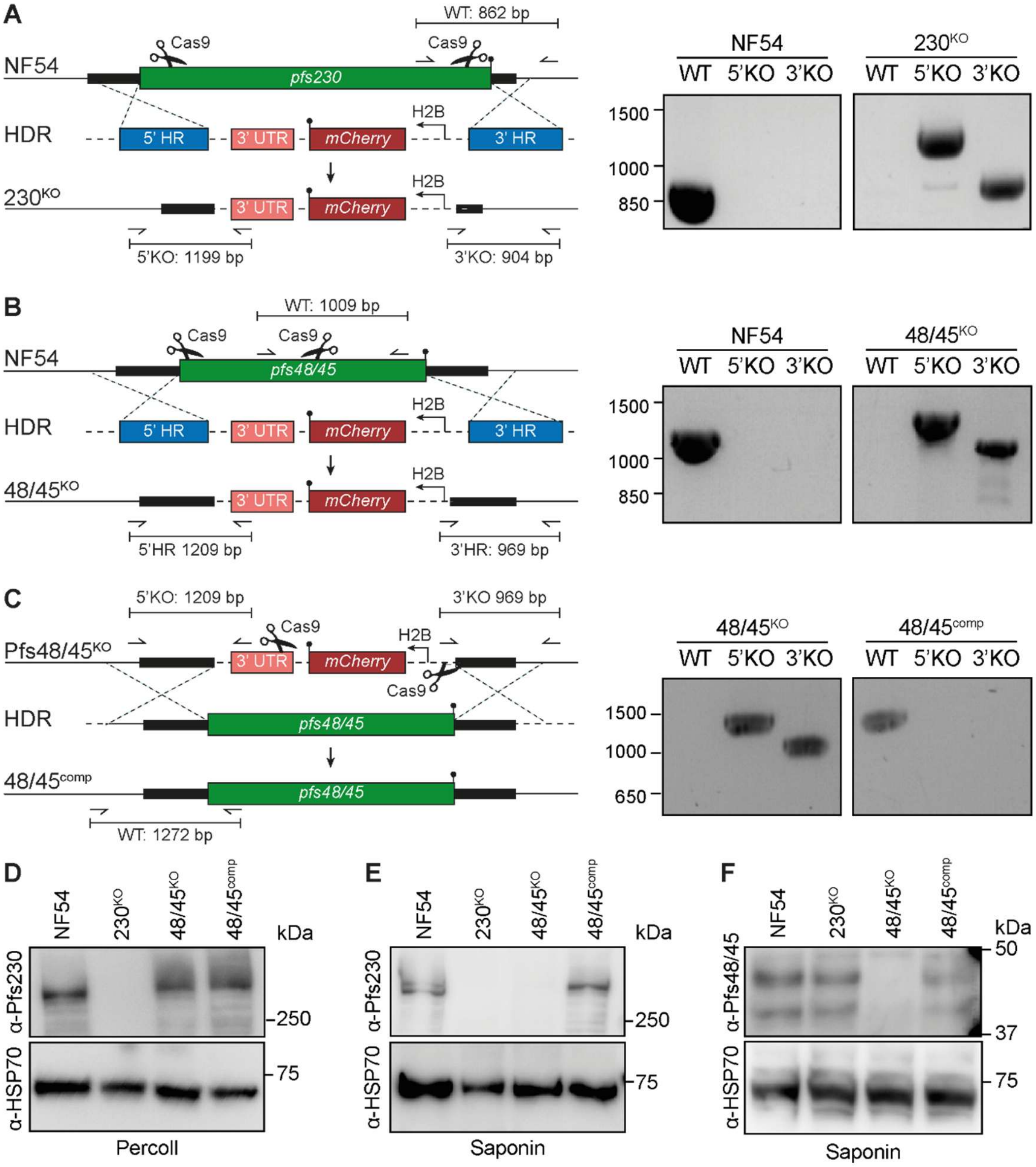


**Fig S2: Generation of stable *pfs230* KO, *pfs48/45* KO, and *pfs48/45* complementation lines.** (A-C) Left: Schematic overview of CRISPR-Cas9-based genomic engineering for $230^{KO}$ (A), $48/45^{KO}$ (B), and $48/45^{comp}$ (C) parasite lines. Abbreviations: HDR = Homology Directed Repair, HR = homology region, 3’UTR = bi-directional 3’ untranslated region of PBANKA_142660, H2B = Promoter of Pf3D7_1105100. Right: genomic integration PCR to confirm 5’ and 3’ integration. Primer locations and predicted product sizes are depicted in the left inset. **(D-F)** Western blot analyses of Pfs230 (D-E) and Pfs48/45 (F) presence in protein extracts of intact Percoll-purified (D) or saponin-lysed (E-F) gametocytes.

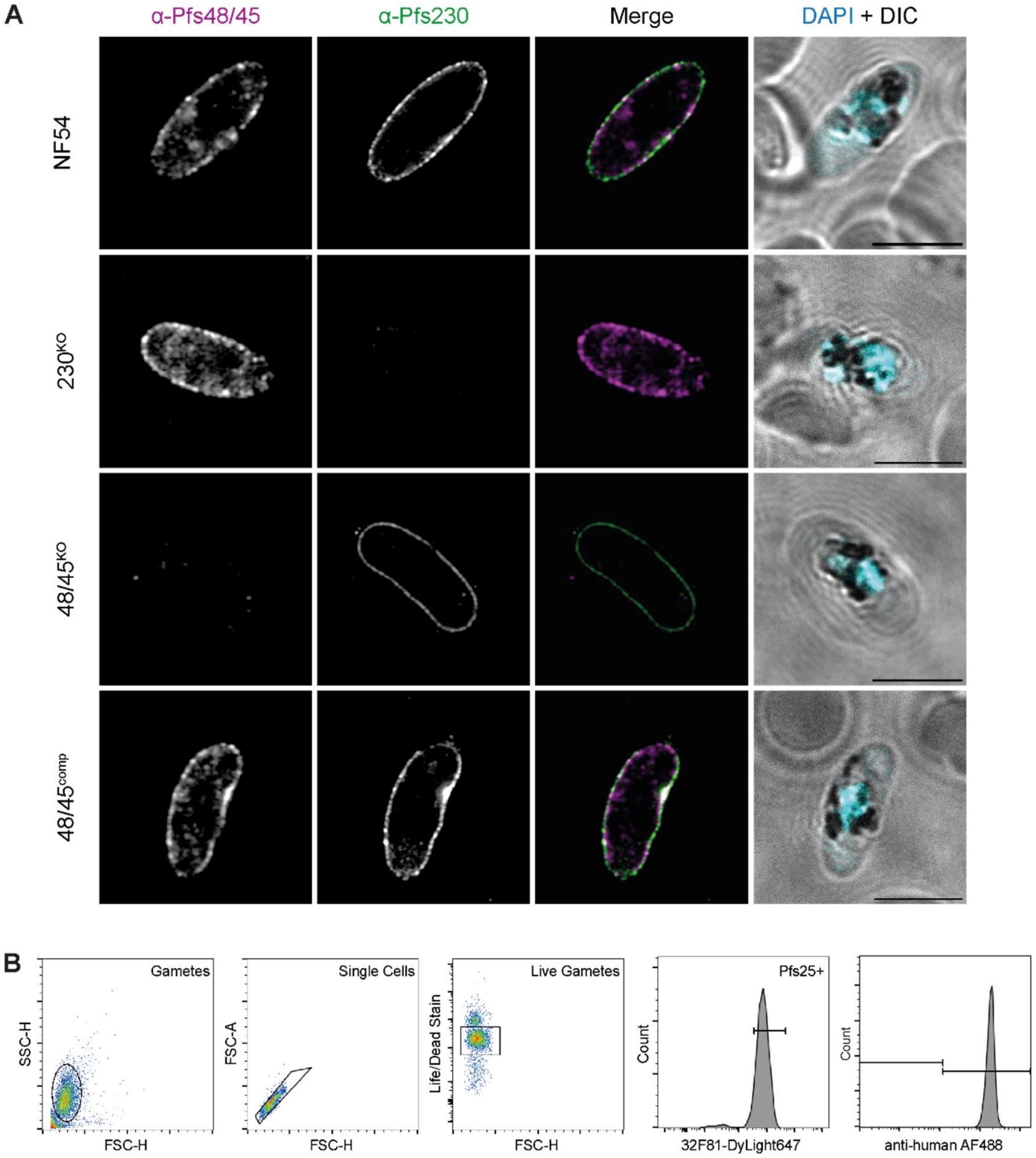


**Fig S3: Localization and expression of Pfs230 and Pfs48/45 in NF54, $230^{KO}$, $48/45^{KO}$, and $48/45^{comp}$ parasites.** **(A)** Representative immunofluorescence microscopy images of fixed and permeabilized stage V gametocytes. Parasites were stained for Pfs48/45 (magenta, mAb 45.1), Pfs230 (green, mAb RUPA-55), and DNA (DAPI, blue). Scale bars: 5 µm. **(B)** Examples of flow cytometry plots to demonstrate the gating strategy for macrogamete antibody binding assays. First, cell debris is removed and single-cell events are selected based on front and side scatter signals. Live cells are selected based on a viability stain stain, after which gametes are selected based on anti-Pfs25 signal (mAb 32F81). The geometric mean fluorescence intensity in the green channel (anti-human mAb conjugated to Alexa Fluor™ 488) is the mean fluorescence intensity.

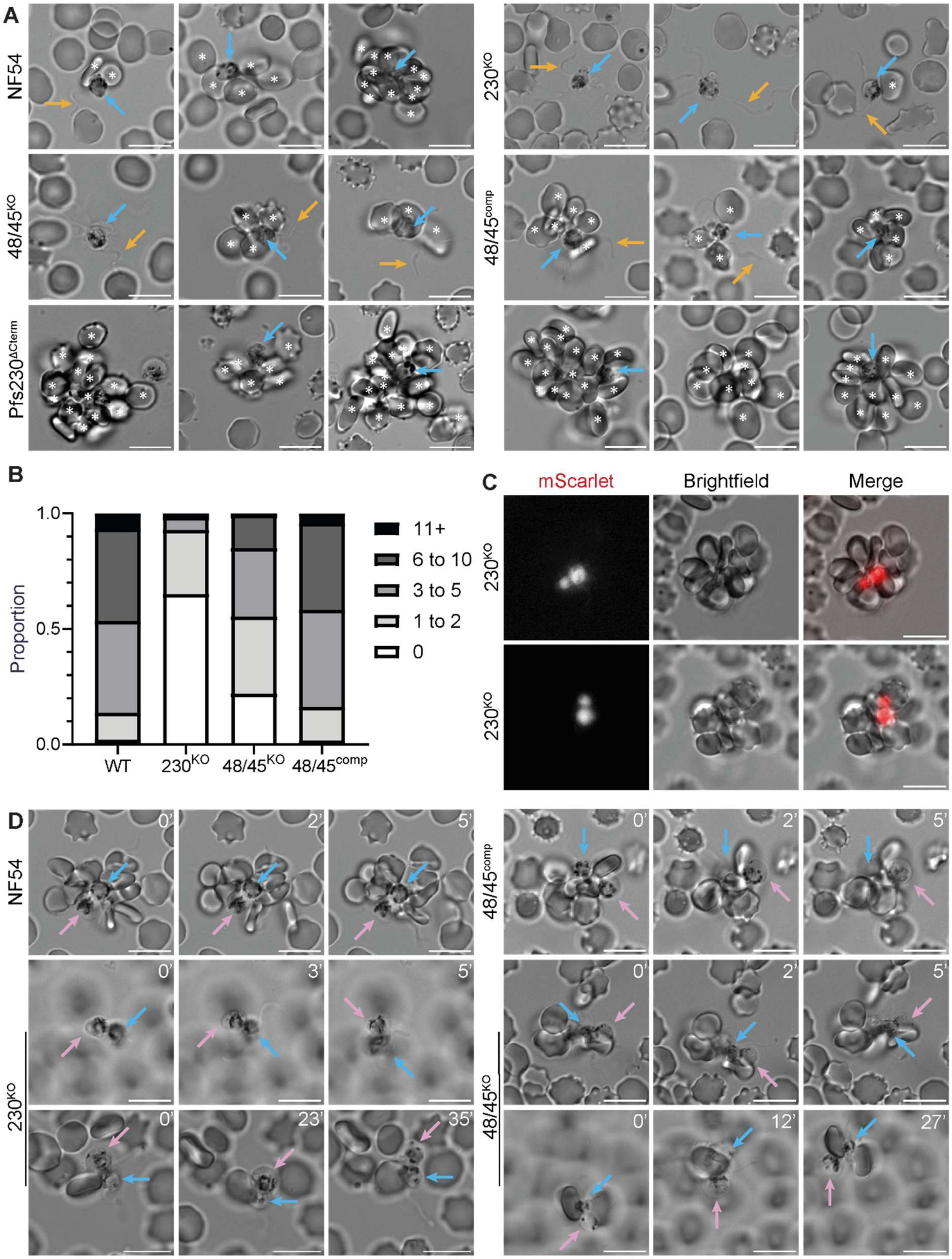


**Fig S4: Interactions of microgametes with RBCs and macrogametes for *pfs230* or *pfs48/45* KO lines. (A)** Examples of exflagellation centres formed by the different parasite lines to represent variation in observed interactions. Single timeframes are shown. Blue arrow: residual body; Yellow arrow: flagellar microgametes; white asterisk: attached RBCs. **(B)** Number of RBCs per microgamete for $230^{KO}$, $48/45^{KO}$, and $48/45^{comp}$ parasites, stratified by exflagellation centre sizes, as in Fig 2B. **(C)** Examples of $230^{KO}$ parasites with multiple attached RBCs.

$230^{KO}$ parasites were confirmed by red fluorescence signal (mCherry). **(D)** Representative examples of time-lapsed stable interactions between microgametes (blue arrow) and macrogametes (pink arrow). Time in seconds is depicted in the top-right corner. Scale bars for all figures: 10 µm.

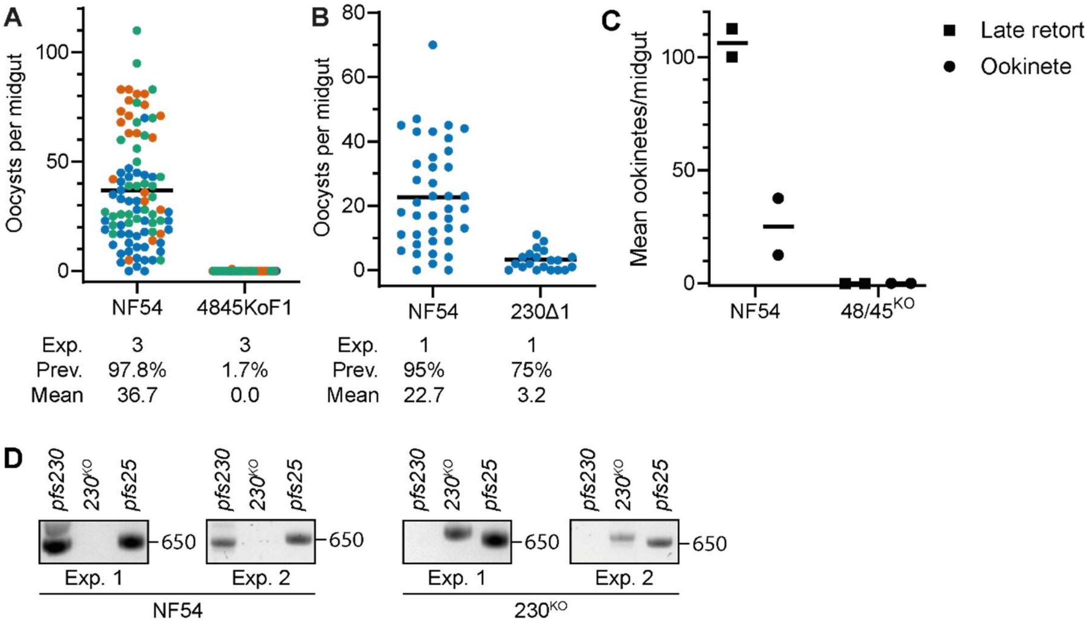



**Fig S5: Mosquito infections with published transient KO lines 4845KoF1 and 230Δ1, and characterization of $230^{KO}$ and $48/45^{KO}$ mosquito infection. (A-B)** Standard Membrane Feeding Assays for 4845KoF1 (A) and 230Δ1 (B) parasites using *Anopheles stephensi* mosquitoes. Each dot represents an individual mosquito midgut, with colours indicating matching experiments (three independent feeds, with matching NF54 controls). Number of experiments (Exp.), oocyst prevalence, i.e. % of mosquitoes with ≥ 1 oocyst (Prev.), and mean number of oocysts are shown below. Raw oocyst counts are shown in Supplementary Information 2. **(C)** Mean number of late retorts (squares) and ookinetes (circles) observed per *Anopheles stephensi* midgut 22 hours post feeding with NF54 wildtype and $48/45^{KO}$ gametocytes. The mean number of parasites was determined from two independent pools of five midguts from a single mosquito infection. n.d. = not detected. **(D)** Semi-nested diagnostic PCR on genomic DNA obtained from a pool of five mosquito midguts on day 9 post infection to detect *pfs230* wildtype or *pfs230* KO genes. A PCR reaction on the *pfs25* gene was used as a positive control. Results are shown from two independent mosquito feeds.

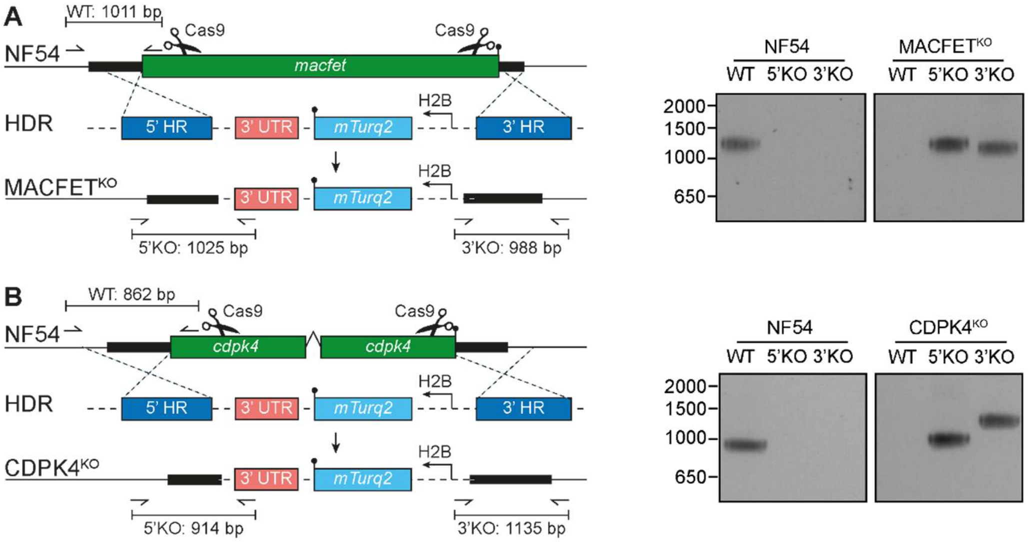


**Fig S6: Generation of MACFET$^{KO}$ and CDPK4$^{KO}$ parasite lines. (A-B)** Left: Schematic overview of CRISPR-Cas9-based genomic engineering for MACFET$^{KO}$ (A) and CDPK4$^{KO}$ (B) parasite lines. Abbreviations: HDR = Homology Directed Repair, HR = homology region, 3’UTR = bi-directional 3’ untranslated region of PBANKA_142660, H2B = Promoter of Pf3D7_1105100. Right: Diagnostic PCR to confirm genomic integration of KO constructs. PCR primer location and predicted product sizes are shown on the left.

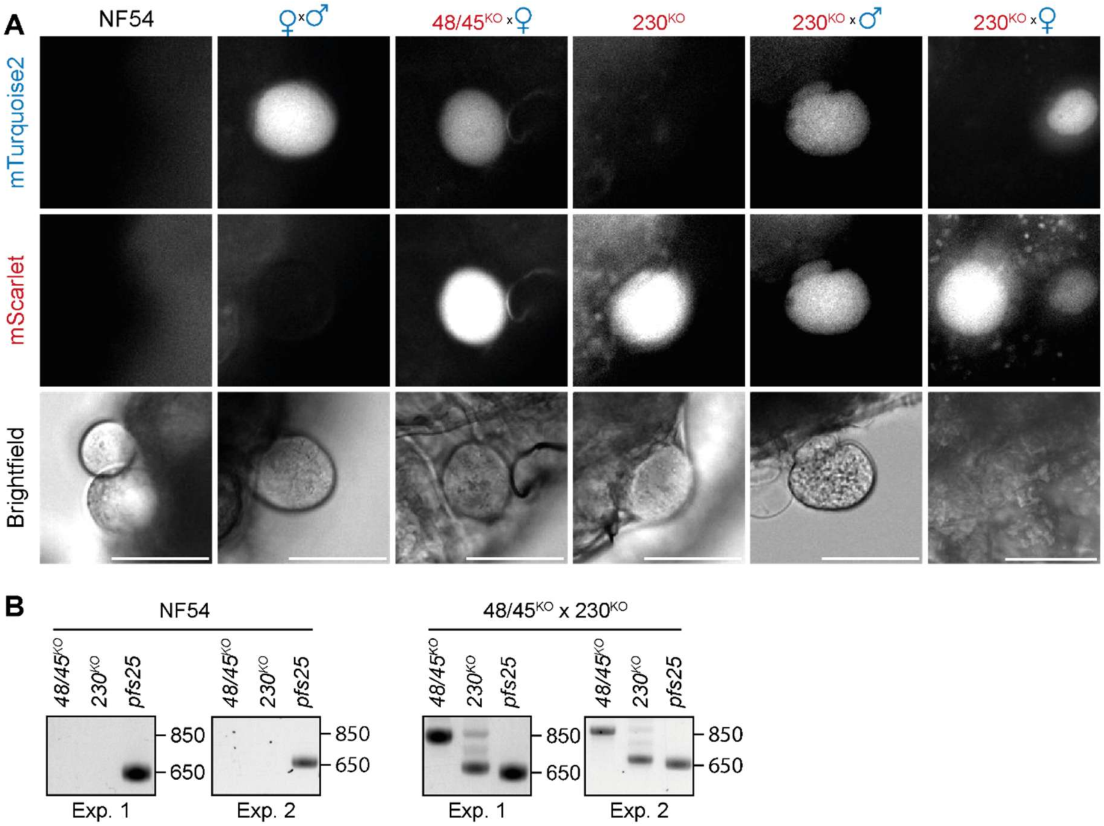


**Fig S7: Molecular analysis of sex-specific crossing experiments. (A)** Representative images of midgut oocysts from different genetic crosses in Fig 5. Male symbol, MACFET$^{KO}$; female symbol, CDPK4$^{KO}$. Scale bars: 40 µm. mScarlet signal represents an oocyst formed after a fertilisation event with at least one Pfs230$^{KO}$ or Pfs48/48$^{KO}$ parent gamete, mTurquoise signal represents an oocyst with at least one MACFET$^{KO}$ or CDPK4$^{KO}$ parent. **(B)** Semi-nested integration PCR on the *pfs230* and *pfs48/45* KO genomic locus, using genomic DNA isolated from mosquito midgut oocysts produced in the 230$^{KO}$ x 48/45$^{KO}$ cross. Results are shown from two independent mosquito feeds.

### Supplementary tables

**Table S1. Overview of Fab fragments used in this study.** Target epitopes are depicted as in Fig 3A, estimates of the antibody concentration needed to achieve 80% transmission-reducing activity in standard membrane feeding assays (IC80 in µg/ml), and number of analysed microgametes in Fig 3A, spread over three biological replicates. [a] Estimate value from limited number of observations.

| Target | Antibody | Epitope | $IC_{80}$ | Reference | # MG |
|---|---|---|---|---|---|
| Pfs230 | RUPA-97 | D1-i | 0.7 | Ivanochko[80] | 178 |
| | 4F12 | D1-i | 55 | MacDonald[82], Ivanochko[80] | 162 |
| | LMIV230-01 | D1-ii | 48 | Coelho[83], Ivanochko[80] | 90 |
| | RUPA-38 | D1-ii | >>100 | Ivanochko[80] | 162 |
| | 2A2 | D4 | 1.9 | Roeffen[84], De Jong[85] | 148 |
| | 18F25 | D7 | 10-30 [a] | Roeffen[84], Inklaar[86] | 163 |
| Pfs48/45 | RUPA-58 | D1-i | 7.5 | Kucharska[87] | 156 |
| | RUPA-94 | D1-i | <100 [a] | Fabra-García[45] | 156 |
| | RUPA-46 | D1-ii | 2-10 [a] | Fabra-García[45] | 114 |
| | RUPA-71 | D1-ii | 2-10 [a] | Fabra-García[45] | 162 |
| | RUPA-154 | D2 | 103.1 | Kucharska[87] | 164 |
| | RUPA-160 | D2 | ± 10 [a] | Fabra-García[45] | 170 |
| | TB31F | D3-1a | 0.86 | Kundu[81], Kucharska[87], Ko[88] | 198 |
| | RUPA-50 | D3-1a | 0.4-2 [a] | Fabra-García[45] | 167 |
| | 32F3 | D3-1ab | <25 [a] | Vermeulen[13], Ko[88] | 157 |
| | RUPA-44 | D3-1b | 11 | Fabra-García[45]; Kucharska[87] | 148 |
| | RUPA-61 | D3-1b | ± 10 [a] | Fabra-García[45] | 146 |
| | RUPA-117 | D3-1b | ± 10 [a] | Fabra-García[45] | 155 |
| Negative controls | n/a (PBS) | n/a | n/a | n/a | 145 |
| | PGDM1400 | HIV Env. | n/a | Sok(79) | 171 |
| | 15C5 | Pfs230D1 Non-binder | >>100 | Lee[89], Ivanochko[80] | 163 |

**Table S2: Oligonucleotides used in this study.** Blue nucleotides highlight the CRISPR-Cas9 guide RNA sequence. Red nucleotides depict restriction sites used for cloning. Underlined sequences depict the inserted *gfp* PAM-guide sequence.

| | Function | Sequence |
|---|---|---|
| **CRISPR-Cas9 guide plasmid oligonucleotides** | | |
| p1 | Pfs48/45 N-term FW | tattgTCTGGTAATATTTTAAACTC |
| p2 | Pfs48/45 N-term RV | aaacGAGTTTAAAATATTACCAGAc |
| p3 | Pfs48/45 Internal FW | tattgTATAGAAGGGAGAAGTGCTA |
| p4 | Pfs48/45 Internal RV | aaacTAGCACTTCTCCCTTCTATAc |
| p5 | Pfs230 N-term FW | tattgATATGTATACCAGGATAATG |
| p6 | Pfs230 N-term RV | aaacCATTATCCTGGTATACATATc |
| p7 | Pfs230 C-term FW | tattgTTAATGATGGCTCTTGATTG |
| p8 | Pfs230 C-term RV | aaacCAATCAAGAGCCATCATTAAc |
| p9 | biUTR FW | tattgCTTCAATGGATAATGTATAG |
| p10 | biUTR RV | aaacCTATACATTATCCATTGAAGc |
| p11 | *gfp* FW | tattgAAAGGAGAAGAACTTTTCAC |
| p12 | *gfp* RV | aaacGTGAAAAGTTCTTCTCCTTTc |
| p13 | MACFET N-term FW | tattgAATGTTGACTGCAATAAAGA |
| p14 | MACFET N-term RV | aaacTCTTTATTGCAGTCAACATTc |
| p15 | MACFET C-term FW | tattgAAAGACACATCAAAGCGTTA |
| p16 | MACFET C-term RV | aaacTAACGCTTTGATGTGTCTTTc |
| p17 | CDPK4 N-term FW | tattgGAAATGAAAGAGAGTAGTGT |
| p18 | CDPK4 N-term RV | aaacACACTACTCTCTTTCATTTCc |
| p19 | CDPK4 C-term FW | tattgGTGATGTCAGCTCAGAATGT |
| p20 | CDPK4 C-term RV | aaacACATTCTGAGCTGACATCACc |
| **HDR template - primers** | | |
| p21 | Pfs48/45 KO 5’ FW | cagtaagcttcgcatttcgatgaaaaacaaatatg |
| p22 | Pfs48/45 KO 5’ RV | cagtgagctccgcagaaatatataacatcatgtataaaag |
| p23 | Pfs48/45 KO 3’ FW | cagtccatgg**ccggtgaaaagttcttctccttt**gctcatgatatgtattaaaaataaattaaag |
| p24 | Pfs48/45 KO 3’ RV | cagtgaattctgaatgtaaaatatatgatacgcaaagtac |
| p25 | Pfs230 KO 5’ FW | cagtaagcttgtataggtacatataaaaacatatgtgtgtag |
| p26 | Pfs230 KO 5’ RV | cagtgagctccatttattaaaagaaaagaaaaatatacgatcaag |
| p27 | Pfs230 KO 3’ FW | cagtccatgg**ccggtgaaaagttcttctccttt**tcgtaaataattaatcaaacatatatataatcaaaagg |
| p28 | Pfs230 KO 3’ RV | cagtgaattcgaactcataggaaaacacacatatgtg |
| p29 | LacZ FW | cagtctcgagagagtgagaccgcagctggcacgacaggtttc |
| p30 | LacZ RV | cagtgcggccgccggttgagaccgtcacagcttgtctgtaagcg |
| p31 | Pfs48/45 comp FW | cagtggtctctagagcgcatttcgatgaaaaacaaatatg |
| p32 | Pfs48/45 comp RV | cagtggtctctcggtgaatgtaaaatatatgatacgcaaagtac |
| p33 | MACFET KO 5’ FW | cagtaagcttggtctctagagcttatgagttgactaaataattttgaggtattcc |
| p34 | MACFET KO 5’ RV | cagtgagctcggtctcttgtcggaagaggaaaaataaatgtatatacggc |
| p35 | MACFET KO 3’ FW | cagtccatggtctctgcacgtatattatagcacatggtgcttccc |
| p36 | MACFET KO 3’ RV | cagtgccggcggtctctcggtgtgtattatttcacttgacgtttttttagacc |
| p37 | CDPK4 KO 5’ FW | cagtaagcttggtctctagaggtttccctatcttttcagtgc |
| p38 | CDPK4 KO 5’ RV | cagtgagctcggtctcttgtcgttgataccttcttctttatatattgtctaatg |
| p39 | CDPK4 KO 3’ FW | cagtccatggtctctgcaccattatcaaataaaccataaatcaattcaatatg |
| p40 | CDPK4 KO 3’ RV | cagtgccggcggtctctcggtctgtgatgatacacattctcacttg |
| **Integration PCR to check genomic integration** | | |
| p41 | $48/45^{KO}$ Int WT FW | gtatatactgattatgagaatagagttgaaac |
| p42 | $48/45^{KO}$ Int WT RV | caattaggaatataaatgttttagccaaaaatcc |
| p43 | $48/45^{KO}$ Int 5’ FW | cagtgaaatgttgataacatgatagtc |
| p44 | $48/45^{KO}$ Int 5’ RV | gcacatccttatatacattatgcacatttatgtatg |
| p45 | $48/45^{KO}$ Int 3’ FW | gatgaacgatttcttaatattgataagtatcatgtg |
| p46 | $48/45^{KO}$ Int 3’ RV | catattacattttaattaattatgtgtccc |
| p47 | $230^{KO}$ Int WT FW | gagccatcattaaatatgtagatctgcaag |
| p48 | $230^{KO}$ Int WT RV | cttacgtattctcattctcattgtggac |
| p49 | $230^{KO}$ Int 5’ FW | cgaatattaaaacaaaaacaatgtctatatatgcg |
| p50 | $230^{KO}$ Int 5’ RV | See p44 |
| p51 | $230^{KO}$ Int 3’ FW | See p45 |
| p52 | $230^{KO}$ Int 3’ RV | See p48 |

| | | |
|---|---|---|
| p53 | $48/45^{comp}$ comp FW | See p43 |
| p54 | $48/45^{comp}$ comp RV | gaacaccttcatttgaaaaattacacttatatc |
| p55 | $48/45^{comp}$ KO 5’ FW | See p43 |
| p56 | $48/45^{comp}$ KO 5’ RV | See p44 |
| p57 | $48/45^{comp}$ KO 3’ FW | See p45 |
| p58 | $48/45^{comp}$ KO 3’ RV | See p46 |
| p59 | $MACFET^{KO}$ Int WT FW | caagtataatttatagtattatatacaatataggaag |
| p60 | $MACFET^{KO}$ Int WT RV | ctattctttgagtatttgtaattcttatcgtg |
| p61 | $MACFET^{KO}$ Int 5’ FW | See p59 |
| p62 | $MACFET^{KO}$ Int 5’ RV | See p44 |
| p63 | $MACFET^{KO}$ Int 3’ FW | See p45 |
| p64 | $MACFET^{KO}$ Int 3’ RV | catttttaatgcgtactaaaaatgtatataag |
| p65 | $CDPK4^{KO}$ Int WT FW | ctaggtaaagtattaatatattgtgtgtaaaaaaaagg |
| p66 | $CDPK4^{KO}$ Int WT RV | gttaacactcgatacctcttgtccc |
| p67 | $CDPK4^{KO}$ Int 5’ FW | See p65 |
| p68 | $CDPK4^{KO}$ Int 5’ RV | See p44 |
| p69 | $CDPK4^{KO}$ Int 3’ FW | See p45 |
| p70 | $CDPK4^{KO}$ Int 3’ RV | gagcaccatcagaacttaagggttg |
| **Analytical PCR for oocyst genomic DNA** | | |
| p71 | *pfs230* WT FW | See p47 |
| p72 | *pfs230* WT RV_1 | See p48 |
| p73 | *pfs230* WT RV_2 | GCAAAAATGAACAAACATCACACGAAGATGTG |
| p74 | $230^{KO}$ FW | See p45 |
| p75 | $230^{KO}$ RV_1 | See p48 |
| p76 | $230^{KO}$ RV_2 | See p73 |
| p77 | *pfs25* FW_1 | ATTTACATTATAAAAAAGCATACTGA |
| p78 | *pfs25* RV_1 | TTATTCTTTTAAAAATGAATAAACTTTAC |
| p79 | *pfs25* FW_2 | TGAAAATAGTATAAACATAATGCTTAG |
| p80 | *pfs25* RV_2 | ATGAATAAACTTTACAGTTTGTTTCT |
| p81 | $48/45^{KO}$ FW | See p45 |
| p82 | $48/45^{KO}$ RV | See p46 |
| p83 | $48/45^{KO}$ RV | See p24 |
| **Synthesized dsDNA constructs** | | |
| | mTurquoise2 | ATGGTAGCTAGCGTGAGCAAGGGCGAGGAGCTGTTTACCGGGGTGGTGCCCA<br>TCCTGGTCGAGCTGGACGGCGACGTAAACGGCCACAAGTTCAGCGTGTCCGG<br>CGAGGGCGAGGGCGATGCCACCTACGGCAAGCTGACCCTGAAGTTCATCTGC<br>ACCACCGGCAAGCTGCCCGTGCCCTGGCCAACCCTCGTGACCACCCTGTCCT<br>GGGGCGTGCAGTGCTTCGCCCGCTACCCCGACCACATGAAGCAGCACGACTT<br>CTTCAAGTCCGCCATGCCCGAAGGCTACGTCCAGGAGCGCACCATCTTCTTCA<br>AGGACGACGGCAACTACAAGACCCGCGCCGAGGTGAAGTTCGAGGGCGATAC<br>CCTGGTGAACCGCATCGAGCTGAAGGGCATCGACTTCAAGGAGGACGGCAAC<br>ATCCTGGGGCACAAGCTGGAGTACAACTACTTTAGCGACAACGTGTATATCACC<br>GCCGACAAGCAGAAGAACGGCATCAAGGCCAACTTCAAGATCCGCCACAACAT<br>CGAGGACGGCGGCGTGCAGCTCGCCGACCACTACCAGCAGAACACCCCCATC<br>GGCGACGGCCCCGTGCTGCTGCCCGACAACCACTACCTGAGCACCCAGTCCA<br>AGCTGAGTAAAGACCCCAACGAGAAGCGCGATCACATGGTCCTGCTGGAGTTC<br>GTGACCGCCGCCGGGATCACTCTCGGCATGGACGAGCTGTATAAGAGCGCTTA<br>ACTTAAGCAGT |

**Supplementary Information 1: Raw exflagellation centre size counts.** The number of red blood cells per microgamete are reported for each observed individual microgamete, divided per biological replicate. Provided as an overview per figure: Figure 2B (tab 1), Figure 2D (tab 2), Figure 3B (tab 3).

**Supplementary Information 2: Raw oocyst counts in all standard membrane feeding assays reported in this study.** Provided as an overview per figure (tab 1), or per experiment (tab 2).
